# High Performance Calcium Biosensors with Reduced Size, Ligand Stoichiometry and Protein Binding

**DOI:** 10.64898/2026.12.02.770795

**Authors:** A. Valiente-Gabioud, M. Ivanicic, G.M. Calandra, A. Martínez-Sielva, B. Domingo, J. Basquin, C. Basquin, Rae Trainer, J. Llopis, N. Plesnila, O. Griesbeck

## Abstract

Genetically encoded calcium indicators (GECIs) have been continuously improved in terms of signal strength and kinetics, but other fundamental parameters need to follow. Here we present GreenTs, sensors that were engineered by inserting a short calcium binding domain from Troponin C into a bright fluorescent protein backbone. Compared to GCaMP-like sensors, this design led to a reduction of the number of calcium binding sites from four to two or even one at physiological concentrations. This resulted in lower indicator-induced buffering signatures *in vivo*. It also allowed for an approximately 30% reduction in coding DNA requirement. Moreover, interaction proteomics of GreenTs revealed minimal binding of host cell proteins in mammalian cells. GreenTs were optimized for signal strength and kinetics and thus represent compact, high-performance GECIs for monitoring neuronal activity and other calcium signals with reduced calcium buffering and minimal biochemical cross-reactivity.

## Introduction

Genetically encoded calcium indicators (GECIs) were conceived as targetable protein-based emulations of synthetic calcium dyes (1). The intensity-based versions were first implemented by inserting the calcium binding protein calmodulin into a yellow fluorescent protein backbone (2, 3). Subsequently, the fusion of calmodulin and a calmodulin binding peptide to circular permutations of green fluorescent protein provided a viable base for generating high affinity fluorescent calcium biosensors (4, 5). In particular, the GCaMP family of calcium sensors provided the source for prolific development of variants with improving performance and spectral colors (4, 6–10). While enabling exciting new experiments, progressive sensor generations adhered conservatively to early designs. Thus, fundamental aspects of GECI function have largely gone unaddressed, leaving these indicators confined to a state that limits further optimization. For example, in contrast to synthetic calcium dyes, most prevailing sensors typically possess 4 EF-hand type calcium binding sites per molecule, which adds to indicator-induced buffering of calcium transients. Buffering may cause biological effects during long term GECI expression, but it also shapes the reported transients unfavorably by reducing signal amplitudes and slowing time constants (11–13). This is particularly significant as typically high GECI expression levels are desired to increase brightness and signal-to-noise levels during imaging. High cooperativity in calcium binding between these sites makes interpretation of recorded signals more challenging. Lowering the number of binding sites while maintaining strong sensor performance would thus be favorable. Being protein-based, any residual protein interactions of incorporated ligand binding domains, such as calmodulin, with the cellular machinery may pose a burden contributing to abnormal physiology or toxicity (14–16). Finally, a smaller size of the indicator gene could facilitate delivery via viral vectors, where size limits may pose restraints on the capacity to co-package functional elements, promoters or structural markers. Here we show that these issues can be addressed by an altered sensor design and present highly developed and performing intensity-based calcium sensors that we named GreenTs.

### Engineering of GreenTs

We inserted a short, engineered fragment comprising the C-terminal lobe of Troponin C (TnC_min_) (17, 18) into mGreenLantern, a bright fluorescent protein with high folding efficiency and solubility (19) (Fig. 1). This is reminiscent of the original Camgaroo architecture (2) and other sensor prototypes (20, 21). It resulted in a compact and simple sensor architecture encoded by about 0.9 kb of DNA, an approximately 30% reduction compared to GCaMP type sensors (about 1.4 kb) (Fig. 1A). The original N-and C-termini of GFP are conserved. Protein targeting motifs can thus be fused to the fluorescent protein instead of fusion to the calcium sensing moieties, which may allow a cleaner separation between sensor targeting and calcium sensing mechanisms. The minimal calcium binding motif possesses only two calcium binding EF-hands. While there are obvious advantages from such a lay-out, it needed to be demonstrated that enough signal change could be obtained to yield competitive sensors. We implemented a combination of iterative directed evolution and structure-guided mutagenesis to engineer sensors with ever increasing fluorescence changes, fast kinetics and good expression properties in mammalian cells. Overall, we went through 48 rounds of iterative directed evolution in various configurations and screened about 350.000 variants. The sensors with the largest fluorescence change, GreenT.a and GreenT.b, contained re-designed amino acid linkers between the calcium binding domain and mGreenLantern, and several key mutations at the putative protein interface (Fig. 1A, B) between these two domains. When analyzing the parameters of over 600 purified sensor variants we noticed several amino acid exchanges that could help increasing the affinity of sensors without compromising fluorescence change. We systematically tested a number of those exchanges in various backbones to identify sensors with high affinity and large fluorescence change. Indeed, inserting the mutation G194D into the GreenT.b backbone yielded a high affinity sensor that we named GreenT.c. We performed a comprehensive characterization of these variants in vitro (Fig. 1C-G, Fig. 2, Table 1). GreenT.a, GreenT.b and GreenT.c exhibited large calcium-specific fluorescence changes (Fig. 1C, Fig. 2), demonstrating the effectiveness of a small inserted binding domain for initiating large changes in mGreenLantern fluorescence. Affinities in vitro were ∼630 nM and ∼390 nM for GreenT.a and GreenT.b, respectively (Fig. 1D, Table 1). GreenT.c had an affinity of 170 nM (Fig. 1D, Table 1). As expected, sensors exhibited mildly cooperative binding with Hill coefficients (nH) of ∼1.2 to 1.6 (Fig. 2, Table 1), and fast kinetics (Fig. 1E Fig. 2). We also compared GreenTs to GCamP6s (8) and earlier sensors with similar design to GreenTs, namely NTnC (20) and icBTnC2 (22). Fluorescence changes of GreenT.a, GreenT.b and GreenT.c were all larger than those of GCaMP6s, NTnC and icBTnC in vitro (Table 1). Moreover, responses of NTnC and icBTnC were inverted, with fluorescence dimming when binding calcium. These characteristics are very unfavorable under in vivo conditions, as they generate bright basal background fluorescence and reduced signal photons.

**Figure 1.**
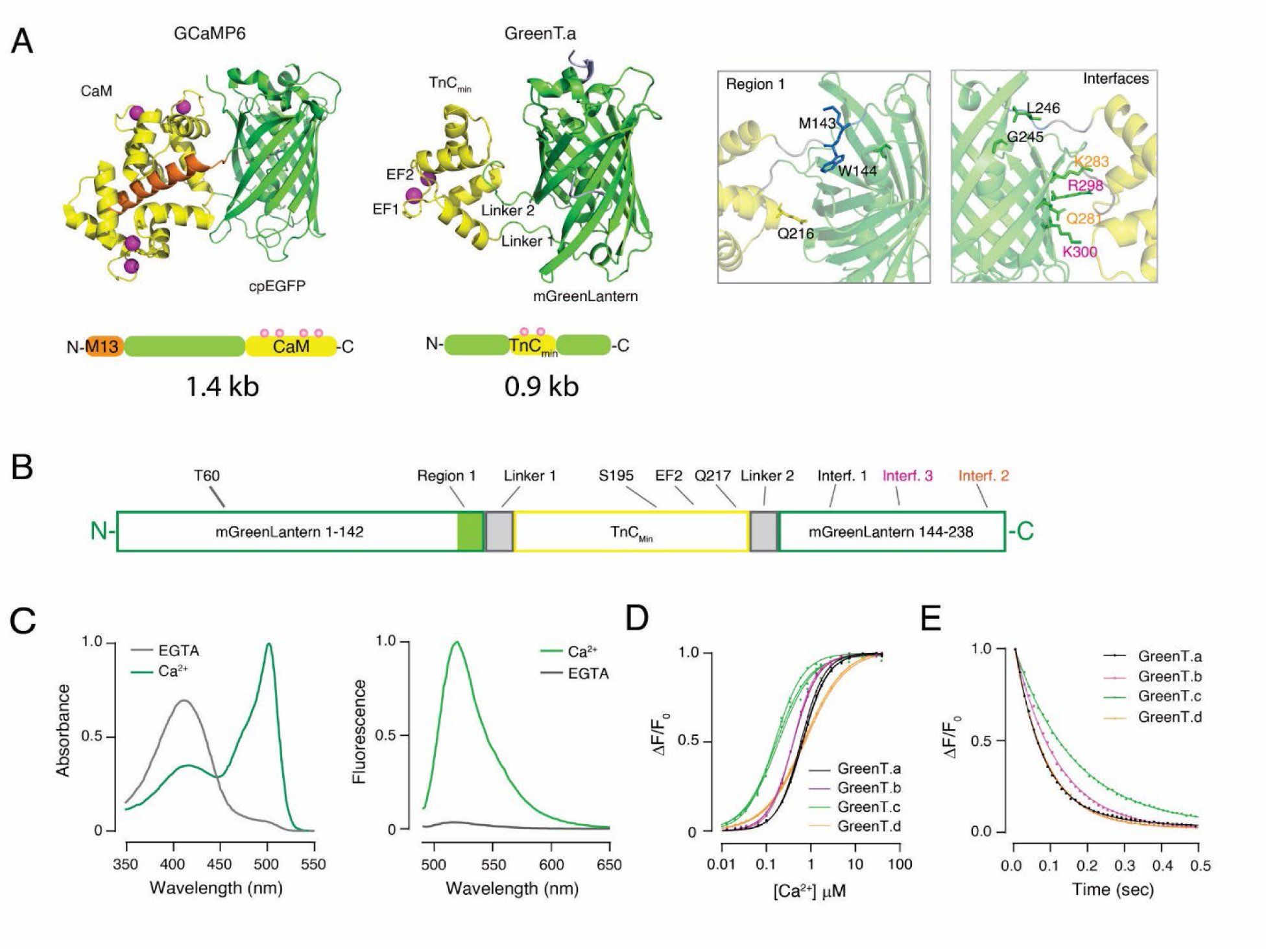
Engineering of GreenTs and basic characteristics. (**A**) GreenTs have a smaller and simpler design compared to GCaMP-type sensors. Structures for GCamP6s and GreenT.a are compared. The fluorescent protein backbones (cpEGFP or mGreenLantern) are colored green. The calcium binding domains calmodulin (CaM) or TnC_min_ are labeled yellow, and bound calcium ions are shown as spheres in magenta. Schematics of the indicator genes are depicted below the corresponding structures. GreenT coding genes are significantly smaller than those for GCaMPs. Right hand panels: Structural details in GreenTs. Important amino acid residues in region 1 and the interface between TnC_min_ and mGreenLantern are highlighted. (**B**). Domain structure of GreenT genes and important regions and residues affecting sensor performance. (**C**) Absorbance and emission spectra of GreenT.a in zero calcium (EGTA) and calcium saturation (Ca^2+^). (**D**) Affinity titrations of major GreenT variants. (**E**). Stopped-flow off kinetics of major GreenT variants.

**Figure 2.**
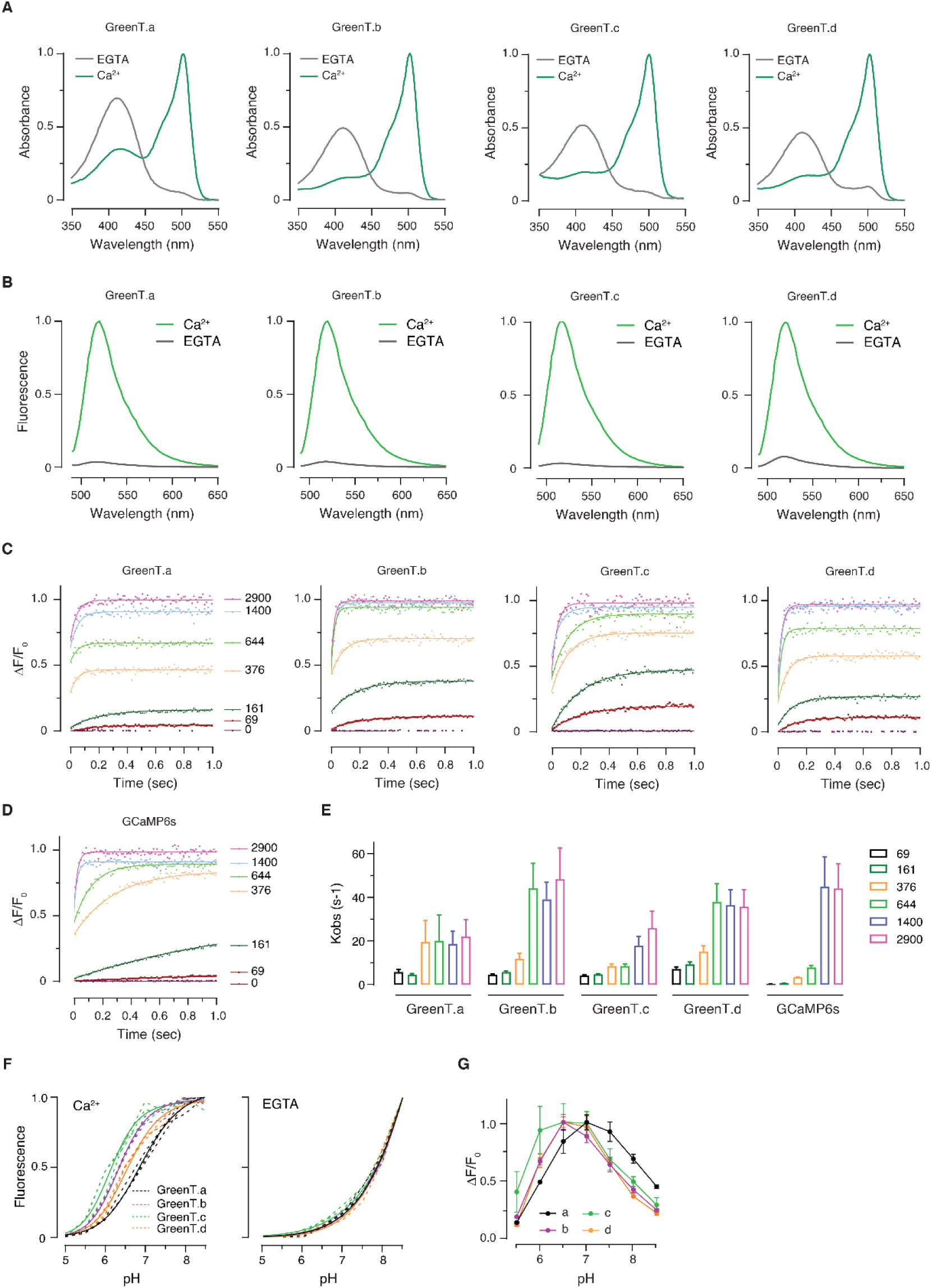
Spectroscopy of recombinant GreenTs. (A). Absorbance spectra of the different variants in the absence or presence of calcium or 2 mM EGTA. (B) Emission spectra of the different variants in the presence of 200 μM calcium or 2 mM EGTA. (C) On-rate curves obtained with increasing concentrations of free calcium. At least three technical replicates were measured for each concentration. Single exponential curves were fitted and overlaid with the experimental data. The concentration of free calcium is indicated in nM next to the curves. (D) GCaMP6s was used as a control variant. (E) The Kobs constant obtained from the fittings at different concentration was compared across variants. (F) pH titrations in the presence of 2 mM CaCl2 (left) or 2 mM EGTA (right). (G) Response obtained at each pH from the curves presented in in F.

**Table 1:**
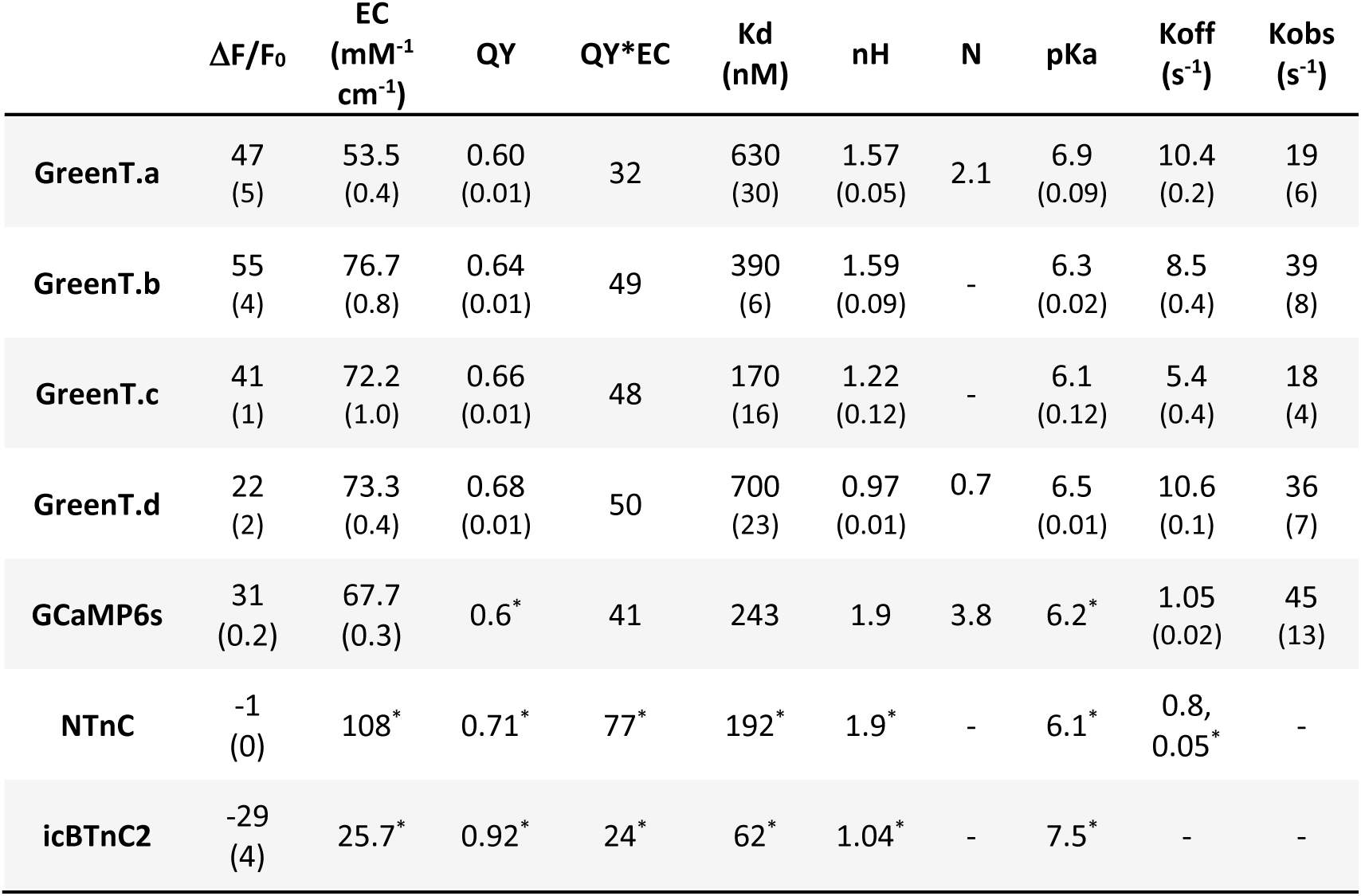
Spectroscopy of recombinant GreenTs, GCaMP6s, NTnC and icBTnC2. ΔF/F0, fluorescence change upon calcium binding; EC (mM−1 cm−1), extinction coefficient of the bound state; Kd (nM), dissociation constant; QY, quantum yield of the bound state; nH, Hill coefficient; N, number of calcium binding sites per indicator molecule; Koff (s-1), off-rate kinetics; Kobs (s-1), the observed on-rate kinetics of the one-phase association process calculated at free calcium concentration of 1.4 µM. For NTnC and icBTnC2, EC, QY and QY*EC are in the apo-state, due to the inverted response behavior. The numbers in brackets are the standard deviations (SD). The values for most measurements are mean of 3 experimental triplicates, apart from calorimetry which was performed in duplicate. For Kobs, technical replicates were done and Kobs was obtained at several free calcium concentrations. *Values taken from literature

|  | **ΔF/F<sub>0</sub>** | **EC<br>(mM<sup>-1</sup> cm<sup>-1</sup>)** | **QY** | **QY\*EC** | **Kd<br>(nM)** | **nH** | **N** | **pKa** | **Koff<br>(s<sup>-1</sup>)** | **Kobs<br>(s<sup>-1</sup>)** |
|---|---|---|---|---|---|---|---|---|---|---|
| **GreenT.a** | 47<br>(5) | 53.5<br>(0.4) | 0.60<br>(0.01) | 32 | 630<br>(30) | 1.57<br>(0.05) | 2.1 | 6.9<br>(0.09) | 10.4<br>(0.2) | 19<br>(6) |
| **GreenT.b** | 55<br>(4) | 76.7<br>(0.8) | 0.64<br>(0.01) | 49 | 390<br>(6) | 1.59<br>(0.09) | - | 6.3<br>(0.02) | 8.5<br>(0.4) | 39<br>(8) |
| **GreenT.c** | 41<br>(1) | 72.2<br>(1.0) | 0.66<br>(0.01) | 48 | 170<br>(16) | 1.22<br>(0.12) | - | 6.1<br>(0.12) | 5.4<br>(0.4) | 18<br>(4) |
| **GreenT.d** | 22<br>(2) | 73.3<br>(0.4) | 0.68<br>(0.01) | 50 | 700<br>(23) | 0.97<br>(0.01) | 0.7 | 6.5<br>(0.01) | 10.6<br>(0.1) | 36<br>(7) |
| **GCaMP6s** | 31<br>(0.2) | 67.7<br>(0.3) | 0.6<sup>*</sup> | 41 | 243 | 1.9 | 3.8 | 6.2<sup>*</sup> | 1.05<br>(0.02) | 45<br>(13) |
| **NTnC** | -1<br>(0) | 108<sup>*</sup> | 0.71<sup>*</sup> | 77<sup>*</sup> | 192<sup>*</sup> | 1.9<sup>*</sup> | - | 6.1<sup>*</sup> | 0.8, 0.05<sup>*</sup> | - |
| **icBTnC2** | -29<br>(4) | 25.7<sup>*</sup> | 0.92<sup>*</sup> | 24<sup>*</sup> | 62<sup>*</sup> | 1.04<sup>*</sup> | - | 7.5<sup>*</sup> | - | - |

In HeLa cells GreenTs expressed well, with no signs of aggregation. Due to the small size of the protein it distributed equally between nucleus and cytosol. We initially benchmarked GreenTs in HeLa cells against GCaMP6s (8) using histamine receptor stimulation (200 µM) to elicit standardized cytosolic calcium rises. GreenT.a and GreenT.b peak ΔF/F responses either equaled or exceeded GCaMP6s responses (Fig. S1).

### Sensors with single physiological calcium binding sites

For a close protein-based emulation of a synthetic calcium dye a 1:1 binding stoichiometry of ligand to sensor might be the final goal. The challenge here lies in the fact that EF-hand calcium binding motifs in proteins typically are paired, with two loops stabilizing each other for high affinity binding (23). A dramatic loss of affinity occurs when isolating a single EF-hand (24). Starting from GreenT.b, we targeted one of the remaining two EF-hand motifs within the minimal TnC domain for inactivation while keeping its stabilizing effect on the other hand, as demonstrated in “Twitch” FRET-based calcium sensors (17). We systematically placed single amino acid insertions into the calcium chelating loop of the N-terminal EF-hand 1 (EF1) which was, predicted by our structural models and previous work (17), less critical for the overall conformational change. A viable solution was provided by the insertion of an additional serine after position 201 immediately after a conserved GDTDKN segment, thereby disrupting the trigonal bipyramidal chelation of the classical 12 amino acid loop. The binding loop, now comprising 13 residues, shifted the calcium ligand registry by one position. As a result, misalignment of critical interactions lead to loss of calcium binding, but the loop still folded within the enclosing helices. The mutation S201+ initially reduced the binding affinities to a Kd of 10 µM. We then introduced mutations that we had identified from previous interface screenings (Q281S / K283R) to increase binding affinities. The affinity of the variant increased to 1.7 µM. As a secondary effect, introduction of the amino acid changes increased the brightness of the calcium-free basal state slightly (Fig. 2), leading to a reduction of the apparent ΔF/F value. This variant, potentially having only one functional binding site for calcium, was named GreenT-SH (for single hand) (Kd = 1.7 µM, n = 0.93). Indicator-induced buffering leaves characteristic signatures on the fluorescence signal to be imaged (12). This effect was expected to be more pronounced in a biosensor with 4 calcium binding sites than one with a single binding site. Stereotype calcium transients of cardiomyocytes in beating hearts provided an excellent testbed to study these effects. We compared GreenT-SH to GCamP6f (8). To this end, we transiently expressed these biosensors in larval zebrafish hearts and analyzed how expression levels influenced both systolic and diastolic amplitudes and kinetics of calcium transients (Fig. 3). To quantify biosensor expression, we fused GreenT-SH or GCaMP6f to the red fluorescent protein mCyRFP1 (25), which exhibits a large Stokes shift and can be co-excited with the green sensors (Fig. 3A, B). The linker sequence between the fluorophores was engineered to minimize Förster Resonance Energy Transfer (FRET) between the green and red fluorophores. Furthermore, by calculating the ratio of green-to-red fluorescence, we corrected for confounding factors such as cell thickness, motion artifacts, and uneven illumination. Fluorescence was confined to the heart, except for yolk autofluorescence. Some cardiomyocytes exhibited strong fluorescence in both the mCyRFP1 and calcium-sensitive channels. This mosaic expression pattern resulted in variable biosensor concentrations across cells, allowing us to assess how the GECIs reported stereotype signals as a function of their expression level and number of binding sites. Figure 3 illustrates ventricular cardiomyocytes expressing varying levels of mCyRFP1-GreenT-SH and mCyRFP1-GCaMP6f, showing both red and green fluorescence and the corresponding pseudocolor ratio images. Recorded traces revealed rhythmic Ca²⁺ oscillations (Fig. 3, Fig. S2). Notably, higher biosensor expression correlated with reduced apparent Ca²⁺ transient amplitudes. We selected larvae exhibiting large intercellular differences in biosensor expression, as inferred from mCyRFP1 fluorescence (Fig 3C, D). An inverse correlation was observed between biosensor concentration and both the ratio and the amplitude of ratio changes during systole and diastole. This shows that elevated biosensor expression attenuates Ca²⁺ transients, likely due to increased buffering capacity. Importantly, GreenT-SH expression had a lesser impact on diastolic and systolic Ca²⁺ levels, transient amplitude, and decay kinetics compared to GCaMP6f (Fig 3E, Table S1), indicating that GCaMP6f exerts a stronger buffering effect due to the combination of a higher number of calcium binding sites and the higher binding affinity.

**Figure 3.**
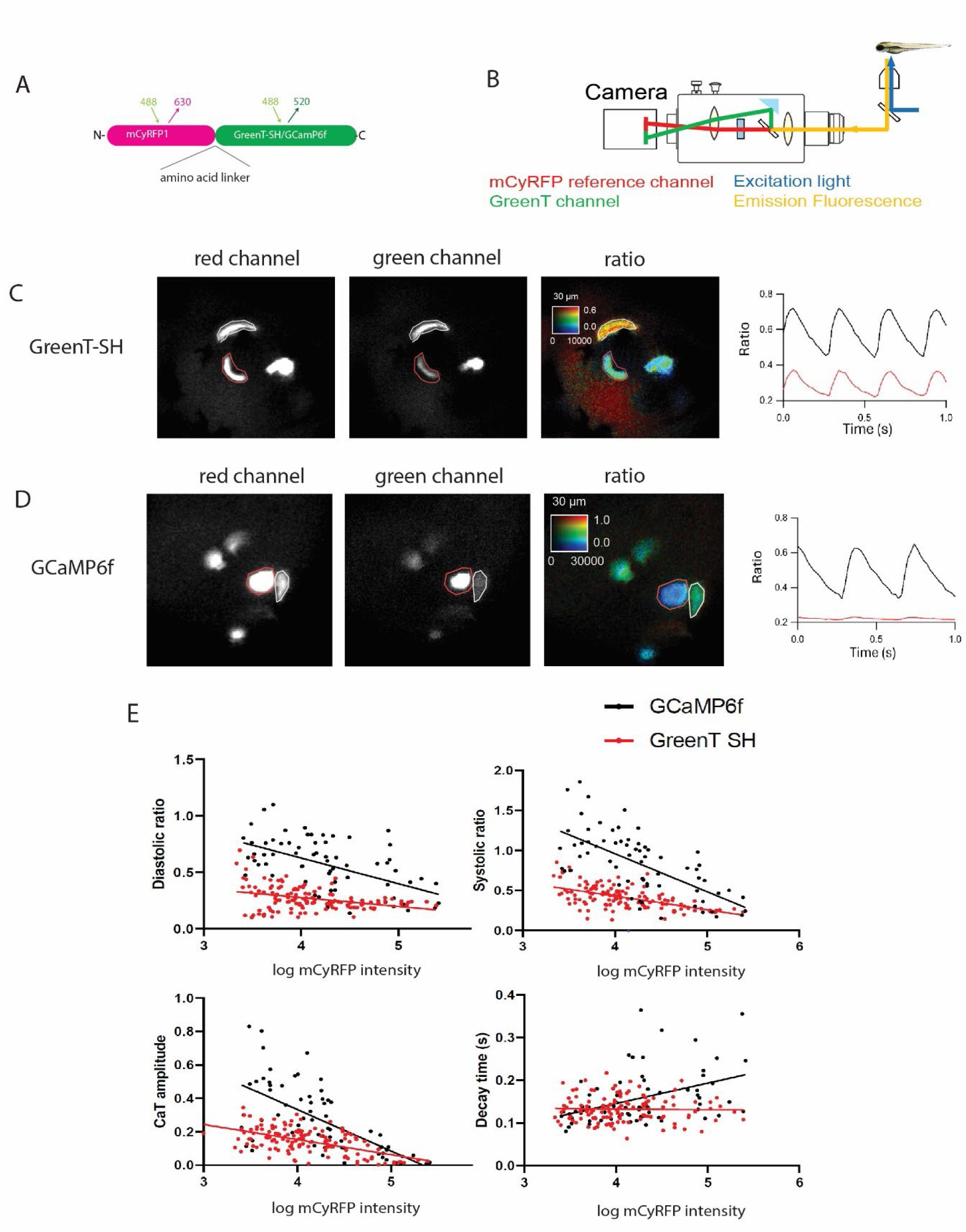
Biosensors with fewer binding sites show less calcium buffering in vivo. Effect of the expression level of the calcium biosensors GreenT-SH and GCaMP6f on the emission ratio in the beating heart of larval zebrafish. (**A**) Indicators (GreenT-SH or GCamP6f) were fused to the red fluorescent reference protein mCyRFP1 to report indicator expression levels. (**B**) Experimental set-up. Green indicator and red reference channels were acquired simultaneously. (C) Representative experiment with variable expression of mCyRFP1-GreenT-SH in ventricular cardiomyocytes is shown. Left, fluorescence intensity image of the reference mCyRFP1 channel; middle, fluorescence intensity image of the GreenT-SH channel; right, ratio image of GreenT-SH/ mCyRFP channels in pseudocolor. (**D**) A representative experiment with variable expression of mCyRFP-GCaMP6f in ventricular cardiomyocytes is shown. Left, fluorescence intensity image of the reference mCyRFP1 channel; middle, fluorescence intensity image of the GCaMP6f channel; right, ratio image of GCaMP6f/ mCyRFP channels in pseudocolor. For both (**C**) and (**D**), regions-of-interest (ROI) were manually drawn on cardiomyocytes expressing the biosensors at different levels. The time-course traces in the graphs correspond to cells with low (black) and high (red) levels of expression in the ratio images. (**E**) Dependence of the diastolic and systolic ratio, the amplitude (systolic minus diastolic ratio) and the decay time of the calcium transient (CaT), on the expression level of mCyRFP1-GreenT-SH and mCyRFP1-GCaMP6f in the ventricle. The expression level of the indicators was estimated as the fluorescence intensity of the reference channel, mCyRFP1 (log fluorescence scale). Each dot represents one cell out of 70 cells for mCyRFP1-GCaMP6f and 131 for mCyRFP1–GreenT-SH, of three independent experiments.

Encouraged by these results we intended to further improve GreenT-SH. Within GreenT-SH we saturation screened an amino acid position (Q217) that we had identified previously to have large effects on binding affinity. Q217H led to a huge increase in affinity (to 180 nM) at the expenses of a reduction of fluorescence change. Finally, using GreenT-SH Q217H as template, we re-screen the critical region 142-144 to rescue fluorescence change. We retrieved a variant that had an affinity of 700 nM, a 22-fold fluorescence change and a bright calcium-bound state (Fig. 1D, E; Table 1, Fig. 2). This variant was named GreenT.d. To confirm the reduced binding stoichiometry, we performed isothermal titration calorimetry (ITC) (26) on GreenT.a, GreenT.d, and GCaMP6s (Fig. 5). The data clearly show that GCaMP6s binds 4 calcium ions, while GreenT.a binds 2 calcium ions, consistent with its two EF-hand motifs (Fig. 5A, B). GreenT.d showed a binding ratio of close to 1, confirming our success in engineering a sensor with a single functional Ca2+-binding site. These in vitro results could be corroborated by studies in live HeLa cells. For this purpose, we generated non-fluorescent variants of GreenT.a, GreenT.d and GCaMP6s to avoid spectral contamination with fluorescent indicator signals, while keeping its calcium binding properties (Fig. 4, 5). This was achieved by replacing the tyrosine central to the chromophore with cysteine, an approach that eliminates chromophore formation but leaves folding of the ß-barrel intact (27). A blue fluorescent protein was co-expressed to verify expression level (Fig.4, 5). When BlackT.a, BlackT.d or DarkCaMP6s were co-transfected into Hela cells together with fluorescent GreenT.a, the sensors attenuated calcium transients in HeLa cells, depending on number of calcium binding sites and affinity. There was significantly lower peak reduction of GreenT.a signals observed when BlackT.a or BlackT.d were co-transfected compared to DarkCaMP6s (Fig. 5D, E).

**Figure 4:**
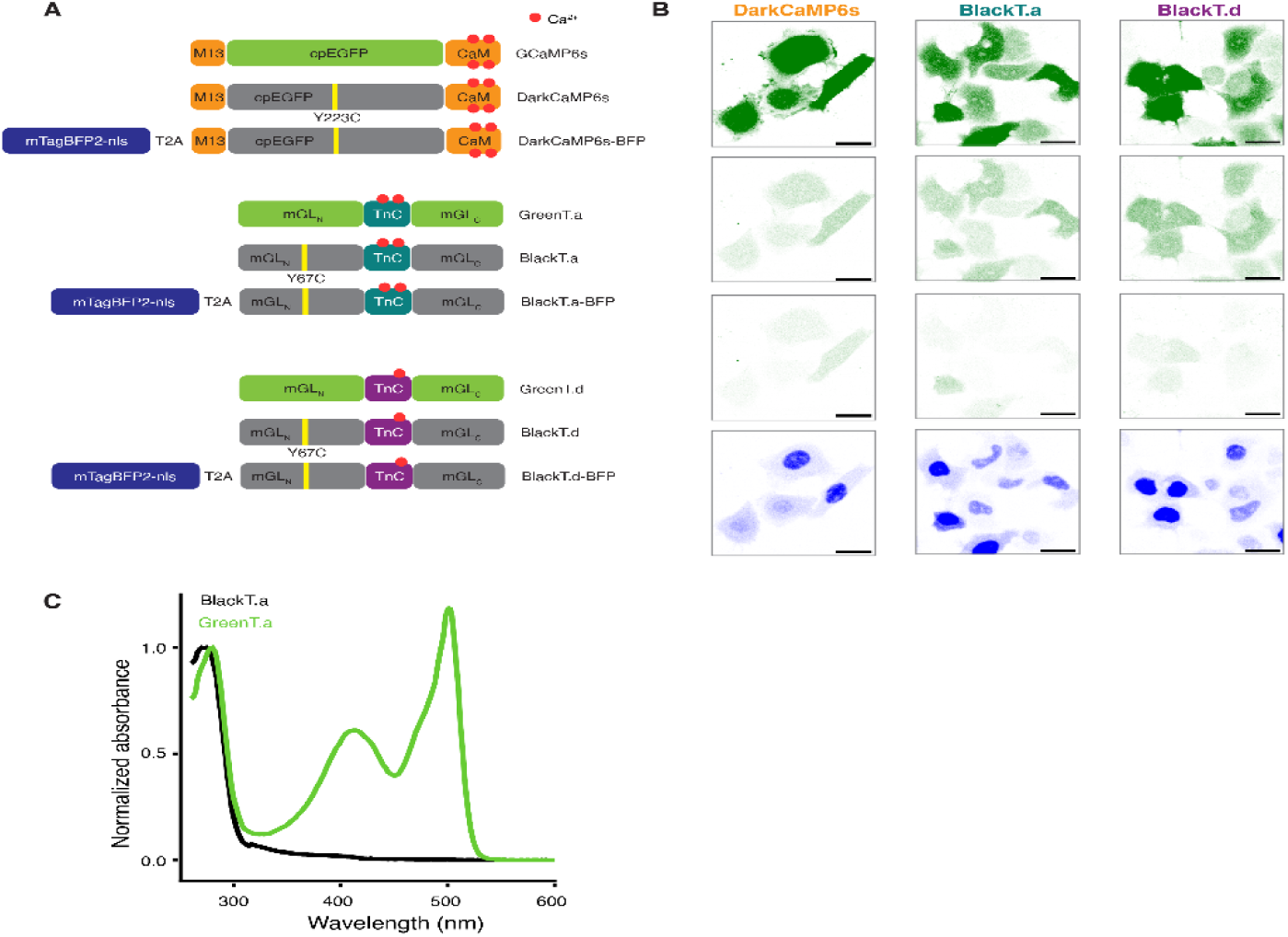
Generation of dark indicators. (A) Schematic of creation of the dark calcium indicators used. Yellow line represents the mutation in the fluorophore. Red circles depict the number of calcium ion binding sites in the calcium-binding domains. (B) Representative examples of cells analyzed in Figure 5 per each experimental condition at different time points. Left to right: HeLa cells expressing GreenT.a with DarkCaMP6s, BlackT.a and BlackT.d. Bottom to top: BFP channel at t = 0 min., GFP channel at t = 0 min., after application of 200 µM histamine and after application of 2.5 µM ionomycin with 0.5 mM calcium. Scale bar, 20 µm. (C) Absorbance of GreenT.a and BlackT.a in MOPS buffer, normalized to the absorbance value at 280 nm. Notice the absence of peaks at ∼415 nm and ∼500 nm in BlackT.a characteristic of neutral and ionic forms of the mGreenLantern fluorophore, respectively.

**Figure 5:**
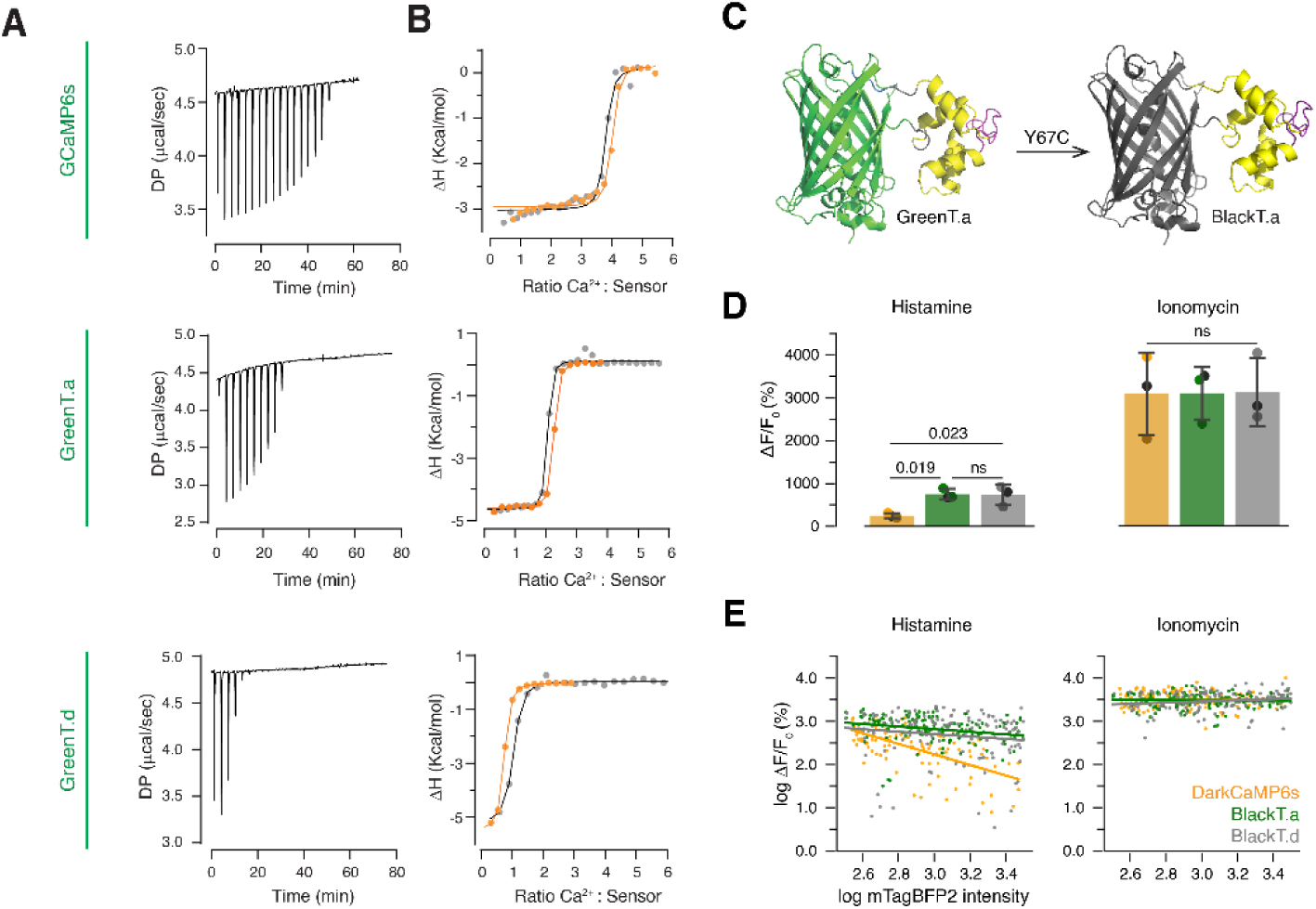
GreenTs have fewer calcium binding sites. (**A**) Isothermal microcalorimetry of recombinant GreenT.a, GreenT.d, and GCaMP6s. Left column shows exemplary titration experiments over time with repeated calcium injections. Note the fast saturation of binding sites in GreenT.a and GreenT.d where continued calcium injections quickly stop to elicit further release of binding enthalpy. (**B**) Summary of calorimentry results. The calculated stoichiometry value N was 3.8 for GCaMPs, 2.1 for GreenT.a and 0.7 for GreenT.d. (**C**) Dark versions of several calcium sensors were generated that fold properly but do not have a functional chromophore anymore. For this purpose, the central tyrosine of the fluorophore was changed to a cysteine. GreenT.a, for example, is turned into BlackT.a BlackT.d and DarkCaMP6s were generated in the same manner. (D) Co-expression of dark sensors leads to peak reduction of histamine (200 µM)-triggered GreenT.a signals in HeLa cells. HeLa cells were co-transfected with GreenT.a and DarkCaMP6s-BFP (orange, *n*=3), BlackT.a-BFP (green, *n*=3,) or BlackT.d-BFP (gray, *n*=3). Fmax could be readily taken for all cases using ionomycine (2.5 µM, in 0.5 mM buffer calcium). The effect is most pronounced when DarkCamP6s is-co-expressed, and mild for BlackT.d or BlackT.a (**E**) Dependency of calcium peak amplitude on dark indicator expression level. Log-transformed normalized fluorescence response of all cells analyzed in (**D**, middle) was plotted against log-transformed mTagBFP2 intensity. Log mTagBFP2 intensity was used as a proxy for dark calcium indicator expression level. Variances of all groups in **D** were compared to each other using one-way ANOVA with Tukey’s *post-hoc* test. Histamine: BlackT.a vs. BlackT.d, 0.986. Ionomycin: DarkCaMP6s vs. BlackT.a, >0.999, DarkCaMP6s vs. BlackT.d, 0.997, BlackT.a vs. BlackT.d, 0.999.

### Reduced Host Protein Binding and Enzyme Activation by GreenTs

We next tested whether the smaller size of the minimal domain and the use of a fragment of heterologous Troponin C may also help in reducing undesirable interactions with host cell proteins that might generate abnormal physiology or contribute to toxicity. To this end, we generated biosensor interactomes of GreenT.a and GCaMP6s in HeLa cells (Fig. 6). Biosensors were fused to poly-histidine tags and used as baits to retrieve host proteins bound to the sensors within HeLa cells. These were then identified and analyzed via mass spectrometry (Fig. 6A). Our results showed that numerous proteins bound to GCaMP6s in the cytosol of HeLa cells (Fig. 6B). A major role of calmodulin in these cells is the regulation of cell motility and cell division. Accordingly, we found the key players of these pathways, all detected repeatedly with high confidence (Fig. 6B). A list of prominent hits is given in Table S2. The protein retrieved with highest significance, IQGAP1, is a calmodulin binding protein involved in coupling calcium signals to cdc42 signaling in these cells (28). In contrast, GreenT.a expression yielded no hits with high significance (Fig. 6B). The only low confidence protein detected, (PCP4, Purkinje Cell Protein 4) is assumed to be a calmodulin-binding protein, possibly bound due to the residual homology of TnC to calmodulin. Since the mass spectrometry data indicate that some GECIs interact with calmodulin-associated cellular pathways, we were interested whether these interactions might result in increased enzymatic activity of the downstream targets. We imaged a FRET/FLIM sensor of Calmodulin-Dependent Kinase II (CaMK II) activation (2dV-Camui) (29) in HeLa cells. CaMK II activity is strictly dependent on calcium-bound calmodulin. In HeLa cells endogenous levels of calmodulin sufficed to elicit small CaMKII sensor signals when calcium was raised (Fig. 6C). These could be substantially boosted when additional calmodulin was co-expressed with the CaMKII sensor. Markedly, co-expression of DarkCaMP6s also significantly boosted CaMKII activation, while co-expression of BlackT.a had no significant additional effect on CaMKII over activation by endogenous calmodulin (Fig. 6C).

**Figure 6.**
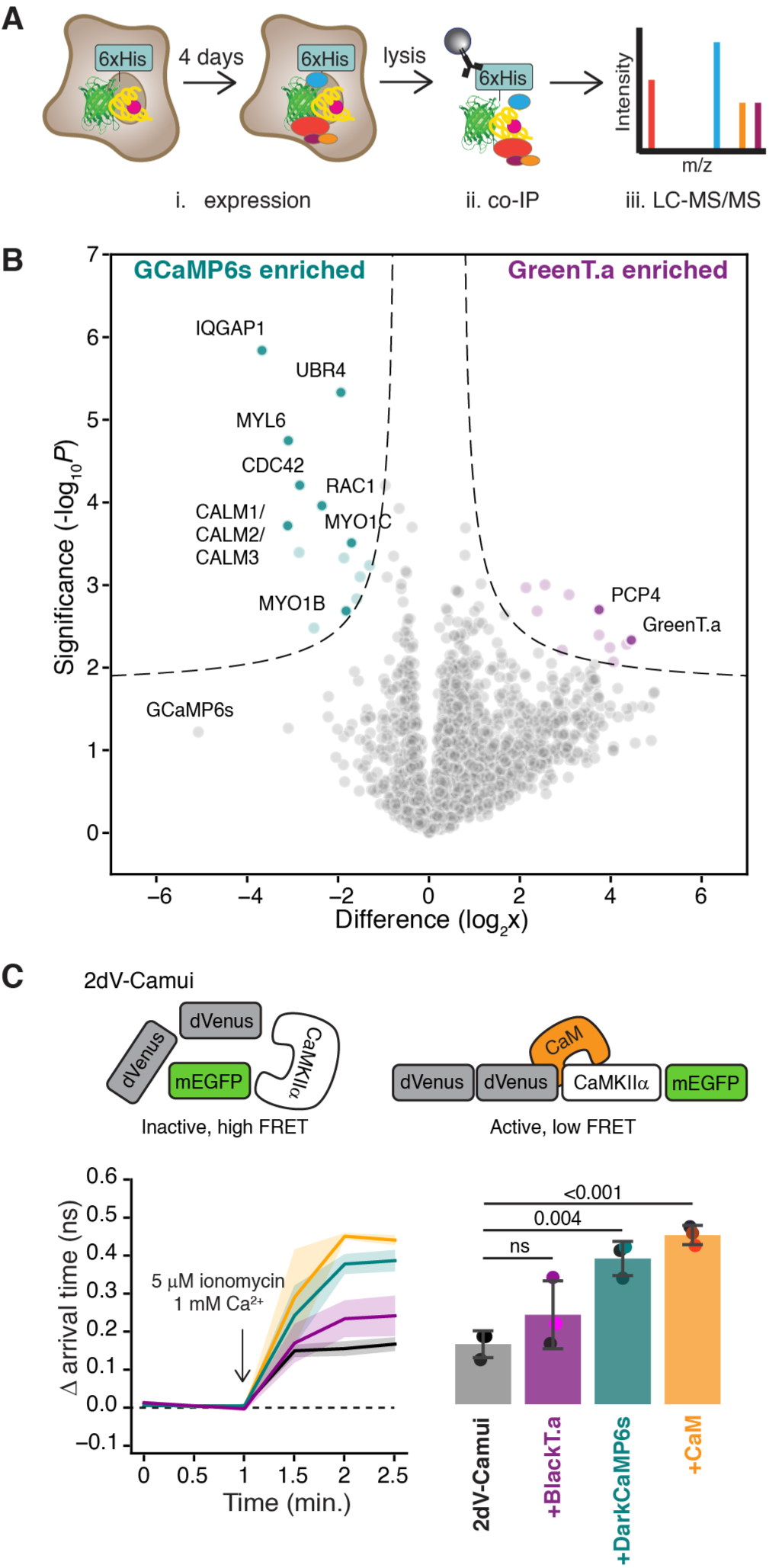
GreenTs are minimally engaged in cellular signaling networks of mammalian cells. (**A**) Interaction proteomics workflow: (i.) HeLa cells expressing His-tagged bait protein GreenT.a or GCaMP6s are lysed and (ii.) co-immunoprecipitated, (iii.) followed by on-bead protein digestion and LC-MS/MS. (**B**) Volcano plot of LC-MS/MS data (two-sided t-test, S0 = 0.2, FDR ≤ 0.065, n = 3). Proteins enriched with GCaMP6s and GreenT.a are shown in teal and purple, respectively. Opaque annotated dots are bait proteins and proteins enriched relative to the negative control. (**C**) CaMKIIα activity in HeLa cells measured with 2dV-Camui co-expressed with BFP (black, n = 3), BlackT.a-BFP (purple, n = 3), DarkCaMP6s-BFP (teal, n = 3), or CaM-BFP (blue, n = 3). (Upper) Schematic of 2dV-Camui CaMKIIα activity indicator in inactive (left) and active state (right). (Lower left) Mean fluorescence arrival time changes during live cell imaging. Orange shaded area indicates presence of stimulants. Dots are median values of individual cell responses in each replicate. (Lower right) Cell responses in the last two time points are summarized in a bar plot and shown as mean ± SD. Variances of all groups were compared to 2dV-Camui using one-way ANOVA with Tukey’s post-hoc test. p-values <0.05 are indicated within the plots. ns p=0.369.

### Validating GreenTs in mouse barrel cortex in vivo

How would GreenTs perform to report neuronal activity in vivo? We chose the medium affinity sensor GreenT.a, fused it to the red fluorescent protein mCyRFP1 for reference and generated an AAV (Adeno-Associated Vector) that drives expression under control of the neuron-specific Synapsin promoter. We examined both spontaneous and evoked calcium dynamics in the mouse barrel cortex. GreenT.a expression was benchmarked to GCaMP8m (10), GCaMP8f (10), and GCaMP6s in mice from the Thy1-GCaMP6s line (TG-GCaMP6s) (30). Following intracortical AAV injection and chronic cranial window implantation, GreenT.a showed robust expression across cortical neurons (Fig. 7A), enabling accurate neuronal segmentation using standard calcium imaging analysis software such as Suite2p (31) (Fig. 7B). We first quantified spontaneous activity to evaluate baseline calcium dynamics. Transients exceeding five standard deviations above baseline were selected to ensure reliable event detection, and all identified events were temporally aligned for comparison (Fig. 7C). Analysis of event kinetics revealed that GreenT.a exhibited larger fluorescence amplitudes than GCaMP8m, consistent with its extended dynamic range. Rise and decay time analysis showed that GreenT.a kinetics were similar to GCaMP8m, significantly faster than GCaMP6s, and slightly slower than GCaMP8f (Fig. 7E–F). To further characterize sensor performance under evoked conditions, we recorded calcium responses during 20 s whisker stimulation induced by a Picospritzer (Parker-Hannifin Corporation) (Fig. 7G). Stimulation elicited prominent calcium transients relative to baseline fluorescence (Fig. 7H, I). Quantification of responsive neurons revealed a smaller proportion of active cells in GreenT.a-expressing populations (34%, 56 cells) compared with GCaMP6s (57.2%, 193 cells) and GCaMP8m (67.5%, 145 cells) (Fig. 7J), well in line with the fact that GreenT.a possesses a lower calcium affinity for calcium relative to the reference sensors. For quantitative comparison, only transients exceeding five standard deviations above baseline were included, and outliers were excluded prior to alignment (Fig. S4). ΔF/F0 values were normalized using the 10 seconds prior stimulation (Fig. 7K). Both peak and mean ΔF/F0 were significantly higher for GreenT.a compared to GCaMP6s and comparable to GCaMP8m (Fig. 7L–M). The greater peak and mean signal amplitudes yielded an expanded dynamic range of responses (Fig. 7N and Fig. S4), further reflected in a higher coefficient of variation compared to GCaMP8m and GCaMP6s, indicating that GreenT.a provides sensitive and wide-range readout of neuronal calcium dynamics in vivo (Fig. 7O). Our results demonstrate that GreenT.a enables robust and reliable monitoring of neuronal calcium dynamics under both spontaneous and evoked conditions. Moreover, the extended dynamic range of GreenT.a allows the detection of a broader spectrum of calcium fluctuations, thereby facilitating the identification of greater biological variability across neuronal populations.

**Figure 7.**
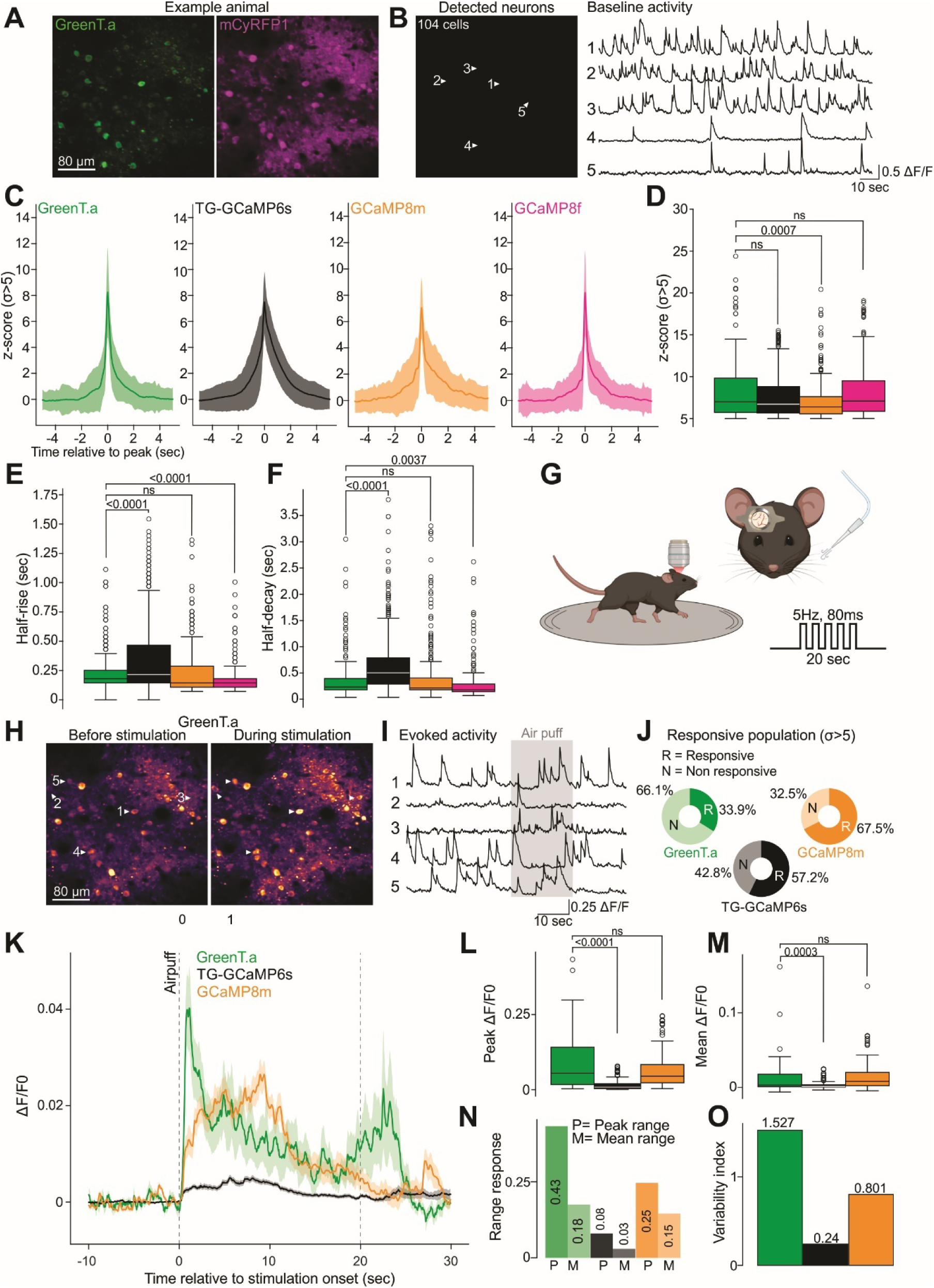
Benchmarking GreenT.a in mouse barrel cortex in vivo. **(A**) Representative field of view showing expression of GreenT.a (left) and mCyRFP1 (right). (**B**) Segmented neurons from the field of view in (**A**), with example GreenT.a-traces shown on the right. Trace IDs correspond to the labeled neurons on the left. (**C**) Aligned detected calcium transients from the indicated sensors. Line plots are presented as mean ± SD (shaded). (**D**) Z–score distribution of detected events, mean ± SD. (**E**, **F**) Quantification of half–rise (**E**) and half–decay (**F**) times of detected events. (**G**) Schematic of the in vivo imaging setup and stimulation protocol. (**H**) Representative field of view as in (**A**), shown before (left) and during (right) whisker stimulation. (**I**) Example GreenT.a-traces from neurons indicated in (**H**). (**J**) Percentage of neurons responding to whisker stimulation above threshold (σ > 5). (**K**) Population responses from neurons expressing the tested sensors. Data are presented as mean ± SEM. (**L**–**M**) Peak (**L**) and mean (**M**) ΔF/F_0_ of detected responses. Boxes show the median and interquartile range (25th–75th percentiles). Whiskers extend to 1.5× the interquartile range. Points beyond the whiskers are considered outliers. (**N**) Peak and mean response range to whisker stimulation. (**O**) Coefficient of variation calculated across all responses from responsive neurons. (**C**-**F**) Data points: GreenT.a: n= 232; GCaMP8m: n= 308; TG-GCaMP6s: n= 697; GCaMP8f: n= 253. (**K**-**M**) Data points: GreenT.a, n= 56 cells; GCaMP8m, n= 145 cells; TG-GCaMP6s, n= 193.

In summary, we present a set of sensors with several competitive features. The lower buffering properties of GreenTs may be helpful in increasing biocompatibility as they reduce indicator-induced calcium buffering within host cells and organisms. Fewer calcium binding sites per biosensor molecule may also be useful for subcellular biosensor targeting to small compartments where the accumulation and concentration of exogeneous calcium binding sites may block physiological processes. Fewer protein interactions of GreenT sensors with host cell proteins may also contribute to biocompatibility and neutrality during expression periods. The small size of the coding DNA may allow more options for co-packaging other markers or effectors into viral vectors where size constraints often pose a major bottleneck. Finally, GreenTs offer themselves as a suitable platform for further improvements in sensor properties or the generation of color variants for spectral multiplexing.

## Acknowledgments

We want to acknowledge the following service facilities of the MPI for Biochemistry: the Biochemistry Core Facility (RRID:SCR_025743), the Crystallization Facility (RRID: SCR_025740), the Protein Production Facility (RRID:SCR_025741), the Mass Spectrometry Facility (RRID:SCR_025745) and the Imaging Facility (RRID:SCR_025739). We also acknowledge the imaging facility of the MPI for Biological Intelligence (RRID:SCR_026797) for service and equipment use. Particular thanks go to Martin Spitaler, Barbara Steigenberger and Claudio Polisseni. Furthermore, we would like to thank Anja Moritz, Theresa Lamprecht and Helena Rapp for technical assistance. We thank Prof. Dr. Jürgen Bernhagen for his support and for allowing us to use the Leica SP8 Dive two-photon microscope for the *in vivo* imaging experiments. 2dV-Camui was a gift from R. Yasuda.

## Author contributions

Conceptualization: OG, AVG

Directed Evolution, Spectroscopy: AVG, MI, RT

Proteomics, Imaging in HeLa cells: MI, AVG

Sensor buffering in zebrafish heart: AMS, BD, JL

Microcalorimetry: CB, JB

Mouse in vivo imaging: GMC, NP

Writing – original draft: AVG, OG

Writing – review & editing: all authors

## Materials and Methods

### Cell lines

HeLa (ATCC) and HEK293T (ATCC CRL-3216) cells were grown in Dulbecco’s Modified Eagle Medium with high glucose, pyruvate (DMEM, Gibco) supplemented with 10% fetal bovine serum (FBS, Gibco), 10,000 units of penicillin, 10,000 µg streptomycin, and 29.2 mg/mL L-glutamine in 0.85% saline (PSG, Gibco), at 37 °C with 5% CO_2_.

### Directed evolution

The screenings were performed as previously described (20). Briefly, DNA libraries were generated using error prone and site saturation PCR, incorporated into E. coli XL1 Blue cells and transferred onto 20-50 LB-Agar plates supplemented with ampicillin (Roth). The plates were incubated overnight at 37 ⁰C and then at 4 ⁰C during 24 hours to favour protein folding prior imaging. Using a home-built screening platform (Supplementary Note), the plates were imaged before and after the addition of 10 ml of screening buffer (30 mM MOPS, 100 mM KCl, 50 mM CaCl_2_, 0.5%, agar, pH 7.2), which was maintained at 42 ⁰C during the screening. Images were acquired and analysed using customized python routines (available in Supplementary data). The DNA of the selected colonies was isolated, the sensors were expressed and purified for further characterizations. The different variants were initially filtered according to its response to calcium (DF/F_0_), then its extinction coefficient (EC), and finally if a suitable candidate was identified, its response was also evaluated in mammalian cells. Calibrations and comparisons were made using GCaMP6s as a control indicator. During the whole development of the sensor, information collected about the impact of single mutations on kinetic and affinity allowed us to tune these parameters in the final variants. Further details on the strategy for directed evolution of GreenTs are given in Supplementary Note.

### Protein purification and in vitro characterization

His-tagged proteins were expressed in E. coli BL21 (Invitrogen) overnight at 37 °C in 50 mL auto-inductive Luria-Bertani medium, supplemented with 0.05% D-(+)-glucose (w/v), 0.2% lactose (w/v), 0.6% glycerol (v/v). Bacterial cells were harvested by centrifugation (4 °C, 10 min, 6000 g) and re-suspended in 10 mL resuspension buffer (20 mM Na_2_PO_4_, 300 mM NaCl, 20 mM imidazole; Sigma Aldrich) supplemented with protease inhibitors (4 μM PMSF, 20 μg/mL Pepstatin A, 4 μg/mL Leupeptin; Sigma Aldrich), 5 μg/mL DNase and 10 μg/mL RNase (Sigma Aldrich). After resuspension, bacteria were lysed with sonication on ice for 7 min (0.8 cycle, 80% power; Bandelin Sonoplus). After centrifugation (4 °C, 30 min at 20000 g), the supernatant was incubated with 200 μL 6% (v/v) Nickel-IDA agarose bead suspension (Jena Bioscience) for 60 min at 4 °C under mild agitation. Agarose beads were collected using 1 mL propylene gravity flow columns (Qiagen) and washed twice with 5 mL resuspension buffer. Finally, proteins were collected using 700 μL elution buffer (20 mM Na_2_PO_4_, 300 mM NaCl, 300 mM imidazole; Sigma Aldrich). The fluorescence change (ΔF/F_0_) of purified GreenT variants was determined by measuring the fluorescence at 520 nm upon excitation at 488 nm in MOPS buffer supplemented with 10 mM EGTA or 1 mM MgCl_2_ and 0.2 mM CaCl_2_. The molar extinction coefficient (EC) was determined using the alkaline protocol, in which the protein concentrations is obtained using the absorption of the denatured chromophore at 452 nm (EC of 44 mM^-1^cm^-1^). Proteins were prepared in MOPS buffer supplemented with 0.2 mM CaCl_2_ and the absorbance spectrum was acquired before and after the addition of NaOH to a final concentration of 0.1 M. The quantum yield was determined relative to mGreenLantern using the slope method, measuring the absorbance and emission spectra of serial dilution of the proteins. The brightness was calculated as extinction coefficient ˣ quantum yield. Experimental triplicates (protein productions) were done for each sensor.

The calcium binding affinity of the sensors was determined using MOPS buffer supplemented with 10 mM EGTA and 1 mM MgCl_2_ by increasing concentrations of Ca^2+^ as previously described (33). The dissociation constant (Kd) values were determined by plotting the log10 values of the free Ca2+ concentrations against the corresponding ΔF/F_0_ values (normalized to the response at 39.8 μM Ca^2+^) and fitting a sigmoidal curve to the plot. Experimental triplicates (protein productions) were done for each sensor.

For measuring the pKa of the sensors a series of MOPS/TRIS/Citrate buffered solutions, supplemented with either 2 mM CaCl_2_ or 2 mM EGTA, were prepared. The pH values were adjusted in 0.5 pH steps from pH 4.5 to pH 8.5 using NaOH and HCl. In a bottom 96 well plate, 200 μl of buffer containing 0.5-1 μM of protein were prepared for each pH value and all emission spectra were recorded. The relative fluorescence values at the emission maximum were plotted against the pH values and a sigmoidal fit was applied. Experimental triplicates (protein productions) were done for each sensor.

Kinetic rates were measured in a Varian Cary Eclipse fluorescence spectrophotometer fitted with an Applied Photophysics RX pneumatic drive unit. For obtaining the macroscopic off-rate constant (Koff), two stock solutions were prepared as follows: a Ca^2+^-saturated indicator solution (30 mM MOPS, 1 mM CaCl2, 2 mM MgCl_2_, 100 mM KCl, ∼ 0.2-1 μM indicator, pH 7.2) and a BAPTA solution (30 mM MOPS, 100 mM KCl, 20 mM BAPTA, pH 7.2). The stopped-flow experiment was carried out at room temperature (∼23 °C) and the two solutions were mixed with an injection pressure of 3.5 bar. Excitation was set to 480 nm and emission was detected at 520 nm. The decay time (τ, s) was determined by fitting a single or double-exponential curve to the fluorescence response using Prism. Experimental triplicates (protein productions) were done for each sensor. Macroscopic on-rate kinetics (Kobs) were obtained by mixing the Ca^2+^-free buffer containing the protein (30 mM MOPS, 100 mM KCl, 1 mM MgCl_2_, 1 mM EGTA, ∼ 0.2-1 μM indicator, pH 7.2) and solutions containing increasing concentrations of CaCl_2_ (30 mM MOPS, 100 mM KCl, 0.2-1 mM CaCl_2_, 1 mM MgCl^2^, 1 mM EGTA, ∼ 0.2-1 μM indicator, pH 7.2). Concentrations of free Ca^2+^ were calculated using WEBMAXC STANDARD. Sensors were measured at least three times at each calcium concentration.

### Microscopy and cytometry of sensors in mammalian cell lines

For the fluorescence response determinations, the cells were seeded in 35 mm glass-bottom dishes (Mat-Tek) pre-coated with Poly-L-lysine (Sigma) and transfected with the different constructs one day before imaging, according to the manufacturer instructions (Lipofectamine 3000). The imaging buffer used for these experiments was Hank Balanced Salt Solution (HBSS) supplemented with MgCl_2_ 1 mM (Gibco). Time-lapsed images were acquired in a Leica Stellaris5 microscope with a 20x oil-immersed objective and the response to Histamine (200 μM final concentration) was measured. At the end of the experiment CaCl_2_/Ionomycin (0.5 mM and 1.5 µg/ml respectively) was added to measure the maximum response to calcium.

In order to determine the molecular brightness in mammalian cells, mScarlet3 (34) was fused at the N-terminus of selected variants separated by a T2A peptide. All sensors were compared to the mScarlet3-T2A-mGreenLantern construct, using confocal microscopy and flow cytometry. In all cases, the brightness was obtained in the presence of CaCl_2_ 0.5 mM/Ionomycin 2 µg/ml. Microscopy measurements were done as described for the fluorescence response, but acquiring two channels: green channel (sensor) with excitation at 488 nm and emission between 500-530 nm, and the red channel (mScarlet3) with an excitation of 561 nm and emission between 590-650 nm. The ratio F_488_/F_561_ was calculated for each variant. Three experimental replicates (dishes) were done, and at least 15 cells were analysed in each dish.

For obtaining the brightness using flow cytometer, HeLa cells were seeded in 35 mm dishes (Corning) and transfected with the different constructs according to the manufacturer instructions (Lipofectamine 3000). Twenty-four hours after transfection, cells were detached using Trypsin (Gibco, ThermoFisher) and collected in DMEM supplemented with 10% FBS. After centrifugation at 1000 g during 5 min, cells were resuspended in 2.5 ml HBSS supplemented with CaCl_2_ 1,5 mM and MgCl_2_ 1 mM and transferred to 5 ml round bottom tubes with cell strainer snap cap (Corning). All samples were evaluated in an Attune NxT Analyzer cytometer (ThermoFisher Scientific) before and after the addition of Ionomycin 5 mg/ml. At least 100.000 events were recorded for each condition and further analysed using FlowJo v10.8.1 (FlowJo, LLC). Events were first gated by forward and side scattering for selecting cells and excluding doublets as shown in the figures. Attune BL1-A channel (Excitation 488 nm - Emission 530/30 nm) was used for monitoring the signal of the sensors and mGreenLantern, and YL2-A (Excitation 561 nm - Emission 620/15 nm) for mScarlet3. Ratio values (F_BL1-A_/F_YL2-A_) were obtained for each cell and normalized to the median value of the mGreenLantern group.

### Zebrafish husbandry and microinjections

Wild-type AB zebrafish (Danio rerio) were kept in the Center for Animal Experimentation of the Albacete School of Medicine with a light/dark cycle of 14/10 h. Fertilized zebrafish eggs in the synchronized stage were obtained following standard procedures and maintained in E3 medium (5 mM NaCl, 0.17 mM KCl, 0.33 mM MgSO4, 0.33 mM CaCl2, pH 7.4 in double distilled water) at 28.5◦C. Transient expression of the biosensors mCyRFP1-Green T-SH and mCyRFP1-GCaMP6f were obtained by the co-injection of transposase mRNA and the cDNA of each biosensor. mCyRFP1-GCaMP6f and mCyRFP1-GreenT-SH were expressed using the pTol vector under the control of the cardiomyocyte-specific myl7 promoter (32). Microinjection needles were prepared with glass capillaries of 1 mm external diameter (TW 100-F, World Precision Instruments, Sarasota, FL, USA) in a horizontal puller (Model P-97, Sutter Instrument Co., Novato, CA, USA) at 589◦C. Microinjection was performed manually on the blastodisc in 1 or 2 cell stage fertilized eggs through the vegetal pole using a microinjection unit (Femtojet, Eppendorf, Hamburg, Germany). The injection volume was 2 nL and the amount of cDNA and mRNA was 200 pg/egg and 150 pg/egg, respectively. The injected eggs were kept in an incubator at 28.5◦C for optimum development up to 3 days post fertilization (dpf). All procedures in zebrafish were carried out in compliance with the UCLM Animal Experimentation Ethics Committee following national and EU regulations (approval identification code dated 16 March 2020, reference 7-2025, Consejería de Agricultura, Ganadería y Desarrollo Rural, Junta de Comunidades de Castilla-La Mancha, Spain).

### Fluorescence In vivo imaging of zebrafish larvae

Larvae at 3 dpf were treated with 75 μM of para-aminoblebbistatin (PAB) (Motorpharma, Budapest, Hungary), a myosin inhibitor, for 2 h before mounting for microscopy. Non-anesthetized 3-day-post-fertilization (dpf) larvae were embedded in 100 μL of 0.3% low-melting-point agarose in E3 medium preheated to 42◦C on a 96-well plate with square wells and a flat optical bottom (ibidi, Grafelfing, Germany). Larvae were oriented ventral side down during the agarose solidification, followed by the addition of 100 μL of E3 medium. Then, larvae were held under a microscope at 28 ◦C for 30 min to obtain a stable heart rate. Fluorescence was acquired from the heart of microinjected larvae in a chamber incubator (PeCon GmbH, Erbach, Germany) at 28◦C. We used a wide-field fluorescence microscope (DMIRE-2, Leica Microsystems, Wetzlar, Germany) equipped with an sCMOS camera (ORCA-Flash 4.0, Hamamatsu Photonics, Hamamatsu, Japan), controlled by Aquacosmos 2.6 software (Hamamatsu Photonics, Hamamatsu, Japan). Larvae were imaged for 5 s at an acquisition rate of 50 frames/s with continuous excitation from an LED source (Lambda TLED+, Sutter Instrument, Novato, CA, USA). A 470/40 ET nm filter (Chroma, Bellows Falls, VT, USA) was used for mCyRFP1-Green T-SH and mCyRFP1-GCaMP6f excitation. A 10× air objective (HC PlanApo 0.45 NA, Leica Microsystems, Wetzlar, Germany) was used for all imaging experiments. The emission from the two fluorescent proteins in each biosensor was captured simultaneously with an image splitter (W-View Gemini, Hamamatsu Photonics, Hamamatsu, Japan), dividing the camera field into two halves, giving two emission channels. A beamsplitter H560 LPXR was used with 525/50 nm and 620/60 nm bandpass filters (all filters were from Semrock, Rochester, NY, USA). Images were acquired at a 16-bit depth with 2 × 2 binning; the spatial resolution was 1.45 μm × 1.45 μm/pixel.

### Zebrafish image processing and data Analysis

Processing and analysis of fluorescence images were performed with the custom software Ratioscope (35), which is available at https://zenodo.org/records/11059482 (accessed on 24 April 2024) under DOI 10.5281/zenodo.11059481, written in IGOR Pro software (WaveMetrics, Lake Oswego, OR, USA). The background intensity was subtracted from each cell. Pixel shift in the emission channels was corrected, and the ratio of Ca2+-sensitive image/reference image was calculated on a pixel-by-pixel basis for each time point. Regions of interest (ROIs) were manually drawn over individual cardiomyocytes. The ratio value for a ROI was calculated as the average of all the pixels’ values weighted by the average intensity of the two channels. As the ratio value of pixels whose fluorescence is close to the background can reach infinite values, pixels whose values were smaller than the minimum displayed ratio/4 or larger than the maximum displayed ratio × 4 were clipped. To reduce the noise in some ratio traces, a Savitzky–Golay smoothing filter was applied. From the obtained ratio traces, several parameters were automatically calculated: mCyRFP1, Green T-SH and -GCaMP6f intensities, systolic Ca2+ (the highest ratio in the cardiac cycle), diastolic Ca2+ (the lowest ratio in the cardiac cycle), Ca2+ transient (CaT) amplitude (ΔRatio, systolic – diastolic ratio), Decay time (time from 90% to 10% ratio during decay of the CaT), Rise time (time from 10% to 90% during the rise of the CaT). Data shown for each cell were calculated as the average of the cardiac cycles within 5 s of continuous recording (250 images).

### Isothermal calorimetry (ITC)

ITC was carried out by using a ITC200 Microcal calorimeter (Microcal; GE Healthcare). All samples were dialyzed first dialyzed in a buffer containing MOPS 30 mM, KCl 100 mM, EDTA 2 mM, pH 7.2 and then in a buffer containing MOPS 30 mM, KCl 100 mM, pH 7.2. The sample in the cell were used at a concentration around 80 μM and the calcium solution in the syringe was at 4 mM. Titrations were carried out at 25 °C with 20–25 injections of 1 μL of the calcium solution into the protein solution. As control for all ITC measurements, the injectant was titrated into buffer. The measurements were made in duplicate. All data were processed and curves fitted using the Origin software (Microcal).

### Interaction proteomics

#### Protein expression

HeLa cells, 1.5 × 10^5^ per replicate, were transfected in triplicates with His-tagged GreenT.a or GCaMP6s in pCAGIG, while three samples were not transfected (negative control). Transfection mix contained 1 µg plasmid DNA and 3 µL TurboFect transfection reagent (Thermo Scientific) diluted in 200 µL Opti-MEM (Gibco), and was prepared separately for each replicate. Cells expressed the proteins for 4 days before collection.

#### Co-immunoprecipitation (co-IP)

Cells were detached with 0.25% Trypsin-EDTA (Gibco) and collected by centrifugation (4 °C, 5 min at 1000 *g*). co-IP was performed using the His Fab-Trap® Agarose kit (chromotek) according to the manufacturer’s instructions. Before use, Lysis and Dilution buffer were supplemented with protease inhibitors (4 μM PMSF, 20 μg/mL Pepstatin A, 4 μg/mL Leupeptin), 5 μg/mL DNase, and 10 μg/mL RNase (all Sigma Aldrich). Cells collected from one replicate were used for one co-IP reaction (25 μL of the bead slurry). Proteins on the beads were submitted to the Max Planck Institute of Biochemistry Mass Spectrometry Core Facility (RRID:SCR_025745) for the liquid chromatography-tandem mass spectrometry (LC-MS/MS) analysis.

#### LC-MS/MS Sample preparation

Proteins bound to beads were incubated for 30 min at 37 °C in 50 µL of SDC buffer containing 1% (w/v) sodium deoxycholate (SDC; Sigma-Aldrich), 40 mM 2-chloroacetamide (CAA; Sigma-Aldrich), 10 mM tris(2-carboxyethyl)phosphine (TCEP; Thermo Fisher Scientific), and 100 mM Tris-HCl (pH 8.0). Bead-bound proteins were subsequently digested on-bead overnight at 37 °C with 0.5 µg trypsin (Promega). Following digestion, peptides were separated from the beads by centrifugation, and the beads were washed once with 100 µL of buffer A (0.1% formic acid). The peptide-containing supernatant and wash fraction were combined and acidified with trifluoroacetic acid (TFA; Merck) to a final concentration of 1% (v/v). Peptides were then desalted using SCX StageTips, vacuum-dried, and reconstituted in buffer A (0.1% formic acid).

#### LC-MS/MS data acquisition

Peptides were analysed by LC–MS/MS using a Vanquish Neo UHPLC system (Thermo Fisher Scientific) coupled to an Orbitrap Exploris 480 mass spectrometer (Thermo Fisher Scientific). Peptides were loaded onto an Aurora Ultimate column (C18, 25 cm × 75 µm, 1.5 µm particle size; IonOpticks) and separated using a linear gradient of buffer A (0.1% [v/v] formic acid in water) and buffer B (80% acetonitrile, 0.1% formic acid) at a constant flow rate of 400 nL/min over 50 min. The Orbitrap Exploris 480 was operated in data-independent acquisition (DIA) mode. Full MS scans were acquired over an m/z range of 300–1650 at a resolution of 60,000 (at m/z 200), with a normalized AGC target of 300% and a maximum injection time of 25 ms. DIA scans covered a precursor mass range of m/z 380–980 using 12 m/z isolation windows with a 1 m/z overlap. Window placement optimization was enabled, resulting in 49 scan events. Precursors were fragmented using higher-energy collisional dissociation (HCD) with a normalized collision energy of 28%. Fragment ion spectra were acquired at a resolution of 15,000 (at m/z 200), with a normalized AGC target of 2000% and a maximum injection time of 40 ms.

#### Data analysis

The raw data were analyzed using Spectronaut 19.0 in directDIA+ (library-free) mode, applying standard settings. The peak list was compared to a predicted library from the human UniProt database (downloaded in 2023, including both TrEMBL and SwissProt entries) and the bait proteins. Cysteine carbamidomethylation was set as a fixed modification, while methionine oxidation and N-terminal acetylation were used as variable modifications. Protein quantification was performed across samples using label-free quantification (MaxLFQ) at the MS2 level.

Spectronaut 19.0 output was analyzed with Perseus version 2.1.3.0. Normalized protein quantities were log_2_-transformed. Proteins with a minimum of two valid LFQ values in at least one experimental group (*n*=3) were accepted for the analysis. Hits with the LC-MS/MS contaminant database were excluded from the analysis. Missing values were imputed with random numbers drawn from a normal distribution with a mean shifted by -1.8 × SD and a standard deviation of 0.3 × SD, where SD corresponds to the standard deviation of LFQ intensities observed in the respective mass spectrometry run. Significance of the protein enrichment in the experimental groups was determined with a two-sided *t*-test (*S*_0_ = 0.2), corrected for multiple hypothesis testing using permutation-based FDR statistics (250 randomizations), and presented in a volcano plot. Resulting matrices and FDR curves were exported and plotted in Python.

### Dark indicators

Dark variants of calcium indicators were prepared by changing the central tyrosine in the fluorophore of the FP backbone to cysteine, resulting in BlackT.a (GreenT.a Y67C), BlackT.d (GreenT.d Y67C) and DarkCaMP6s (GCaMP6s Y223C). mTagBFP2-nls-T2A was added to the N-terminus of the dark calcium indicators to visualize the transfected cells. Resulting constructs were cloned into the pCAGIG mammalian expression vector.

### CaMKIIa activation and calcium buffering assay

#### Cell transfection

The day before transfection, 15 000 HeLa cells per well were seeded in a 96-well imaging plate (Ibidi, #89606). Transfection mix contained 0.1 µg of each plasmid DNA and 0.75 µL TurboFect. Transfection mixes were diluted in 40 µL Opti-MEM, and were prepared separately for each replicate. Cells were imaged 48 hours after transfection.

#### Confocal FLIM microscopy

Images were acquired on Leica STELLARIS 5 DMi8 inverted confocal microscope (Leica) with HC PL APO 20x air objective (NA=0.75) at 37 °C. mTagBFP2-referenced constructs (UV 405 nm, 1.5 % l.p.; HyDS1 440-480 nm, 2 line averages) and 2dV-Camui (WLL pulsed laser 490 nm, 10 % l.p.; HyDS2 500-540 nm, TauContrast, Counting mode, 6 line accumulations) were sequentially acquired every 30 seconds. Cells were imaged in Hank Balanced Salt Solution (HBSS, Gibco) with 1 mM MgCl2 (Sigma-Aldrich). For CaMKII activation assay, cells were stimulated with bath application of 5 µM ionomycin (MP Biomedicals) and 1 mM CaCl2 (Sigma-Aldrich). For calcium buffering, cells were first stimulated with bath application of 200 µM histamine, and then with 2.5 µM ionomycin and 0.5 mM CaCl2.

#### Image processing and data analysis

Raw images were analyzed with FIJI (version 1.54p). Threshold mask was created based on the 2dV-Camui or GreenT.a (green) channel to assign N/A values to background and saturated pixels. Original images were divided by the threshold mask. For the arrival time channel, pixel values were multiplied by 0.097 and subtracted by 1 after thresholding. First frame of the green channel was segmented with cellpose3 (version 3.1.1.2) using built-in cyto3 model and ROIs were saved in ImageJ compatible format. ROI outlines were overlaid to processed images and mean pixel intensity values were measured for all time points. Responses as arrival time changes were calculated in Excel as ATn – (AT) ̅1-3. Responses as normalized fluorescence intensity changes were calculated in Excel using the formula (Fn – F ̅1-3) / F ̅1-3. Using a custom python script, data was cleaned with the following criteria: (1) cells with NaN values were considered as ‘detached cells’ and were excluded from the analysis, (2) based on signals in the first frame, cells included in the analysis: CaMKII assay, cells with 0.05 < ratio(GFP/BFP) < 0.8; calcium buffering, cells with 2.2 < log BFP intensity < 3.5 and 1.5 < log GFP intensity < 2.5. Plotting and statistical testing were performed in python. Details on the statistical test used are indicated in the figure legends.

### AAV vectors

GreenT coding genes were fused to mCyRFP1 and cloned into plasmids driving expression via the minimal synapsin promoter and containing a WPRE element (pAAV1.hSyn1.mCyRFP1-GreenT.x-WPRE.pA) (36). AAV1/2 particles were produced, purified and titered by a commercial vendor (VectorBuilder, Chicago, USA).

### In Vivo Imaging in Mice

#### Cortical cranial window implantation

Surgical instruments were sterilized in a glass-bead sterilizer (Fine Science Tools) before each procedure. Anesthesia was induced via intraperitoneal injection of medetomidine (0.5 mg/kg), midazolam (5 mg/kg), and fentanyl (0.05 mg/kg). Mice were positioned on a thermostatically controlled heating pad (36 °C) and secured in a stereotactic frame. To prevent corneal drying, eye ointment was applied (Bepanthen, Bayer). After disinfecting the scalp with 70% ethanol, the skin was excised and the periosteum gently removed. A circular craniotomy (3 mm diameter) was marked above the contralateral barrel cortex and encircled with a thin barrier of dental acrylic (iBond Self Etch, Heraeus Kulzer), which was cured using a UV polymerization lamp (Demi Plus, Kerr). The skull was thinned with a dental drill (Schick Technikmaster C1, Pluradent) and the bone flap carefully removed under sterile PBS. A 3 mm glass coverslip was then placed over the cranial window and sealed with histoacryl adhesive (Aesculap). The remaining exposed skull was coated with dental acrylic (Tetric Evoflow A1 Fill, Ivoclar Vivadent), and a custom headplate was affixed for subsequent imaging sessions. Postoperatively, animals received subcutaneous carprofen (7.5 mg/kg) for analgesia. Anesthesia was antagonized with intraperitoneal injections of atipamezole (2.5 mg/kg), naloxone (1.2 mg/kg), and flumazenil (0.5 mg/kg). Mice were monitored in a 35 °C warming chamber until full recovery before being returned to their home cages.

#### AAVs injection

For all stereotactic injections, 0.3 µl of viral suspension (diluted 1:10 in PBS to a final concentration of 1 × 10¹² vg/ml) was administered at a rate of 50 nl/min using a Nanoliter 2020 Injector (World Precision Instruments). AAVs were targeted to the contralateral barrel cortex using the following coordinates relative to bregma: −1.1 mm rostrocaudal, −3.3 mm mediolateral, and −0.25 mm dorsoventral. Pulled glass micropipettes (World Precision Instruments) were used for precise viral delivery. After each injection, the pipette was left in place for 5 minutes to permit diffusion of the viral particles before slow withdrawal.

#### In vivo two-photon imaging

In vivo calcium imaging was performed 3 weeks after cranial window implantation and viral injection using a Leica SP8 DIVE two-photon microscope (Leica Microsystems) equipped with one tunable and one fixed laser, a 25× water-immersion objective (NA 1.0), and a motorized stage (Scientifica). GreenT.a was excited at 940 nm, and emission signals were collected at 500–550 nm (cpGFP) and 575–625 (RFP). To minimize phototoxic effects, laser power was maintained at approximately 40 mW below the objective. During imaging sessions, awake mice were head-fixed on a circular imaging platform (Gramophone, Femtonics Ltd). Single-plane time-lapse sequences (27.87 Hz; 512 × 512 pixels) were acquired at a depth of 250–300 µm beneath the cortical surface. After a baseline recording, whisker stimulation (5 Hz, 80 ms pulse duration) was delivered for 20 seconds using a Picospritzer (Parker-Hannifin Corporation). All image processing and subsequent analyses were conducted post hoc.

#### Calcium imaging data analysis

Time-lapse acquisitions of GreenT.a-, GCaMP6s-, and GCaMP8m-expressing neurons were analyzed using established Python-based calcium imaging analysis tools. Raw videos were first denoised with DeepCAD-RT (37) to suppress photon and electronic noise while preserving temporal dynamics. Motion correction was performed using NoRMCorre (38) to correct for motion artifacts, and neuron detection together with calcium signal extraction was carried out using Suite2p (31). Processed ΔF/F traces from identified regions of interest were analyzed using a custom Python pipeline (Python 3.10; NumPy, pandas, SciPy, seaborn, matplotlib). For each trace, baseline fluorescence was corrected using the IModPoly algorithm, followed by z-score normalization. Calcium transient peaks were automatically detected using find_peaks (SciPy) with amplitude and duration thresholds (height ≥ 5 z-scores; duration ≥ 0.1 s). For each event, half-rise and half-decay times were calculated as the intervals between baseline and 50% of the maximum amplitude. Valid events were aligned within a ± 5 s temporal window around the detected peak, and mean peak shapes with standard error were computed. Stimulus-evoked activity was quantified using Python. For each neuron, baseline fluorescence was defined over a 10 s pre-stimulus window, and fluorescence changes were expressed as ΔF/F = (F − F₀)/F₀. Neurons were considered responsive when the z-scored fluorescence during the 20 s stimulation period exceeded 5 SD above baseline. For each responsive neuron, ΔF/F traces were averaged to obtain mean and SEM population responses aligned to the stimulus onset. The analysis further computed the percentage of responsive neurons, maximum ΔF/F amplitudes, and individualized ΔF/F thresholds corresponding to the 5 SD criterion. To ensure robust statistical representation, outliers were identified using the interquartile range (IQR) method, where values below Q1 − 1.5 × IQR or above Q3 + 1.5 × IQR were considered outliers and excluded from summary statistics. Statistical analysis was performed using GraphPad (v.10.3.1; Dotmatics, San Diego, CA, USA).

**Figure S1.**
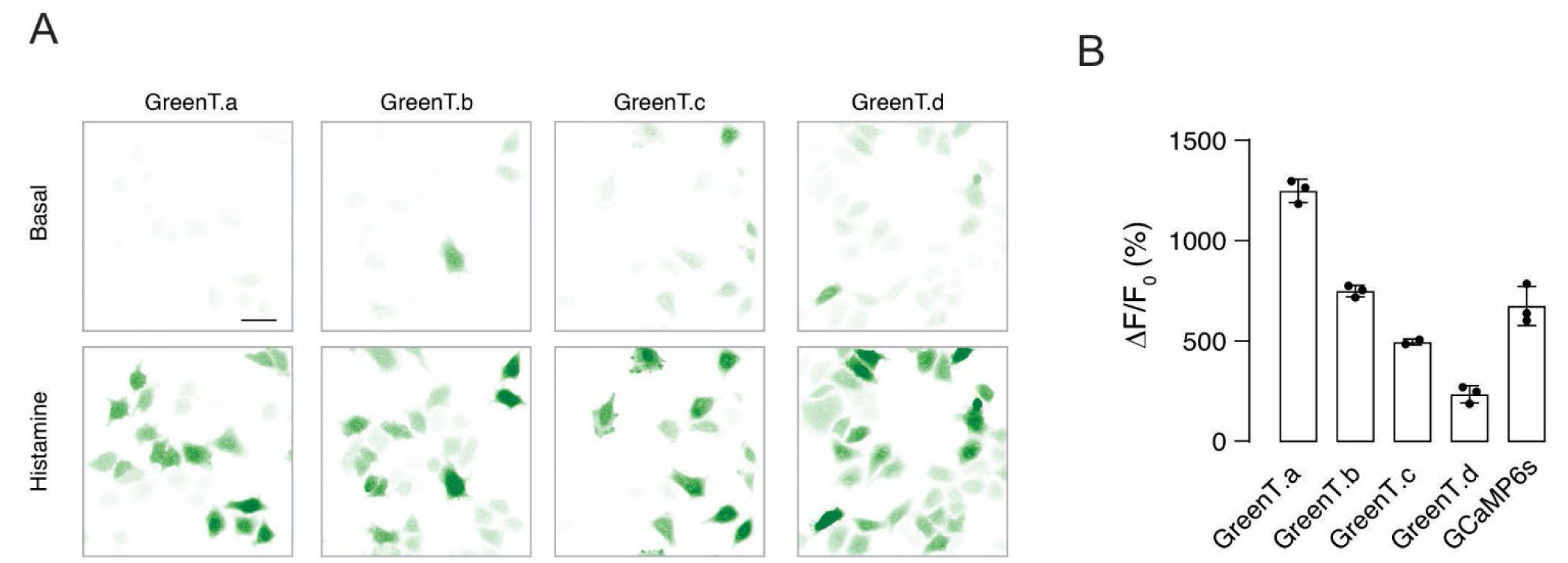
**(A)** Expression of GreenTs in HeLa cells under basal conditions and histamine stimulation. Scale bar, 50 µm. (**B**) Benchmarking GreenTs in HeLa cells. Hela cells were stimulated with histamine (200 µM) and peak responses (mean ± s.d.) of GreenT variants and GCaMP6s recorded under identical standardized conditions.

**Figure S2.**
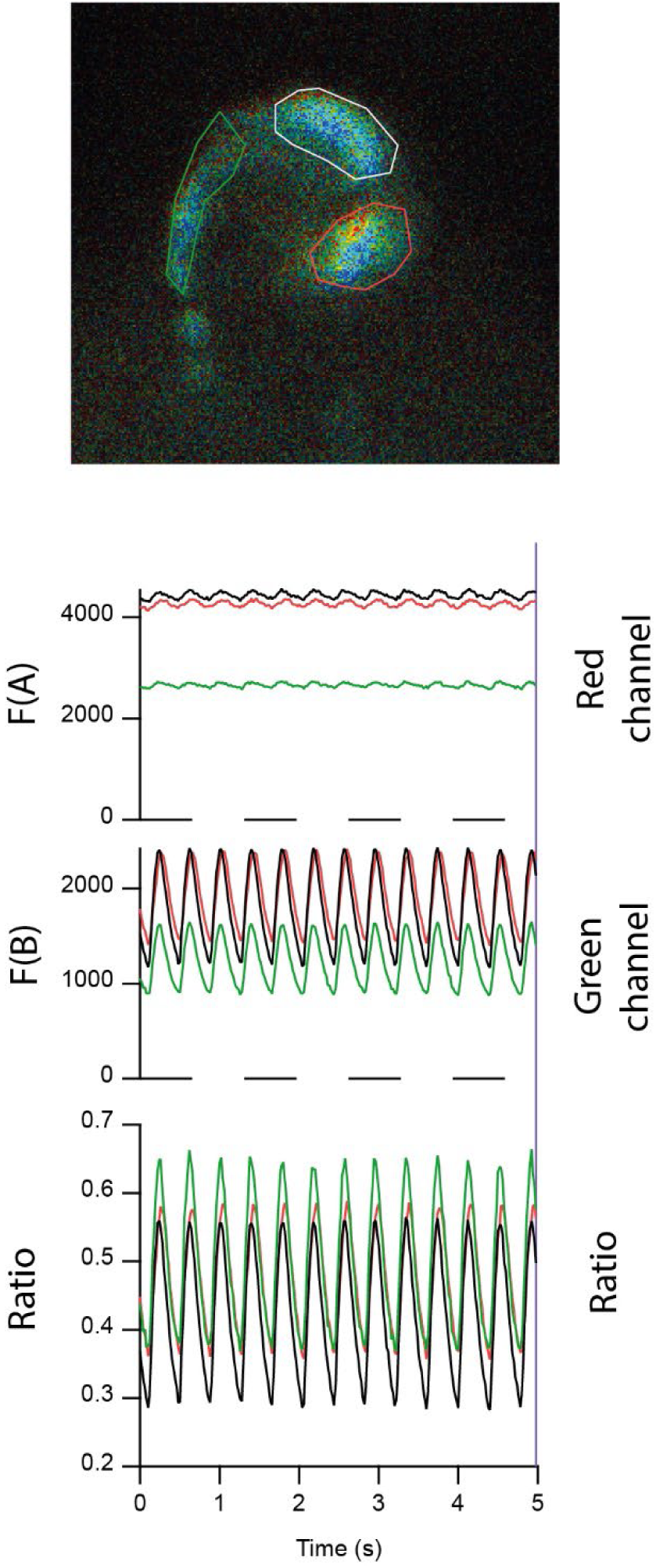
Stereotype nature of the calcium transients in vivo in the heart of 3 dpf zebrafish larvae. Pseudocolored ratio image (GreenT/mCyRFP1 fluorescence) of ventricular cardiomyocytes expressing GreenT-SH in the heart. Larvae were treated with 75 µM para-aminoblebbistatin (PAB) to stop heart motion (top). Fluorescence of mCyRFP1 (F(A)), GreenT-SH (F(B)), and emission ratio (GreenT-SH/mCyRFP1) of individual cardiomyocytes. The reference channel (F(A)) shows slight alterations of fluorescence due to residual contraction of the heart. The oscillations of the GreenT fluorescence reflect the spontaneous calcium transients of the heart.

**Figure S3.**
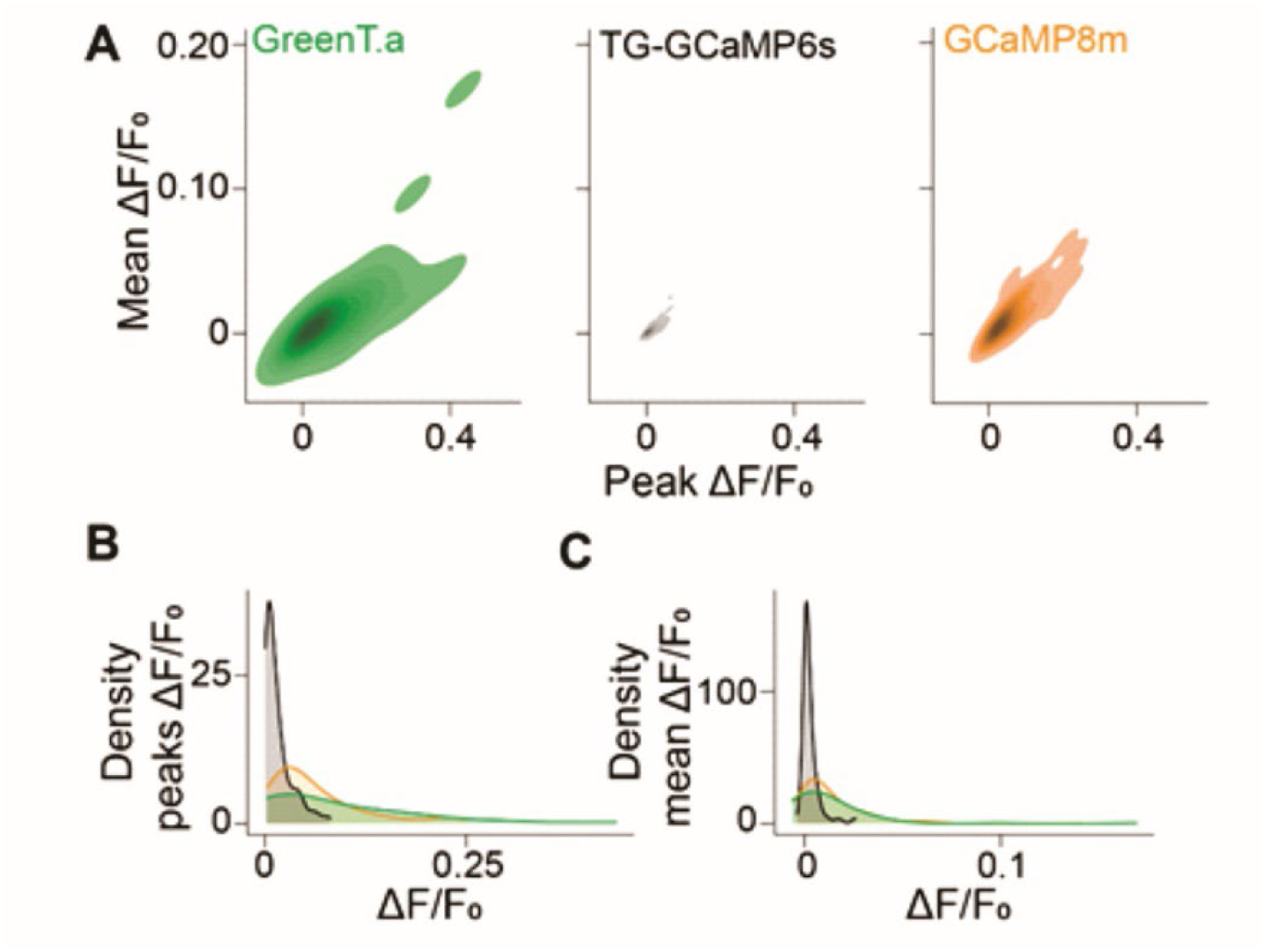
Broader response distribution of GreenT.a signals. A) Bivariate distribution comparing mean and peak ΔF/F₀ values across sensors. Note the broader distribution observed for GreenT.a relative to the other tested indicators. B–C) Density plots of peak (B) and mean (C) ΔF/F0 values for the different tested sensors.

**Figure S4.**
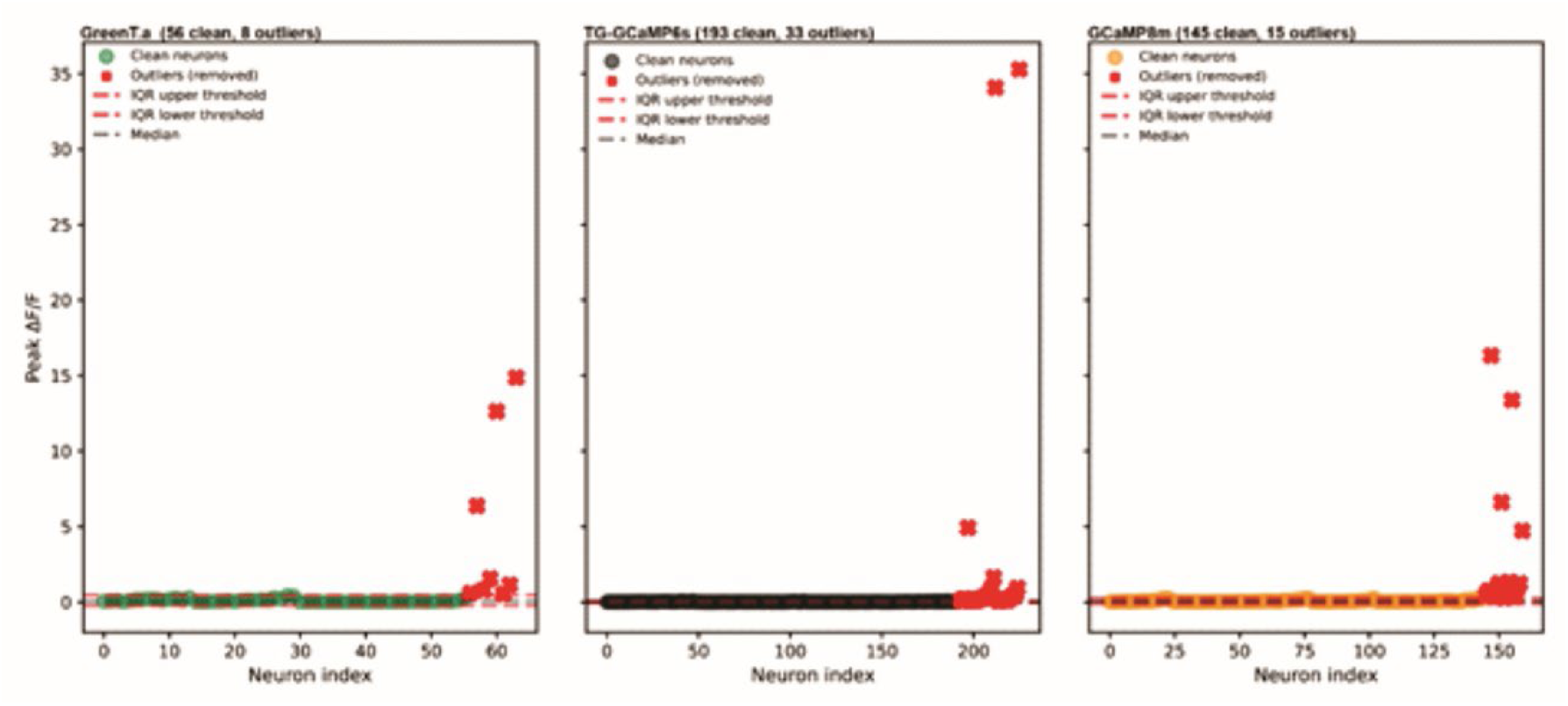
Strategy for outlier identification. Representation of the workflow used to detect and remove outlier calcium responses before statistical analysis. Outliers were defined using an interquartile range (IQR)-based criterion, with data points falling below Q1 − 1.5 X IQR or above Q3 + 1.5 X IQR deemed outliers and omitted from the summarized measures.

**Table S1.**
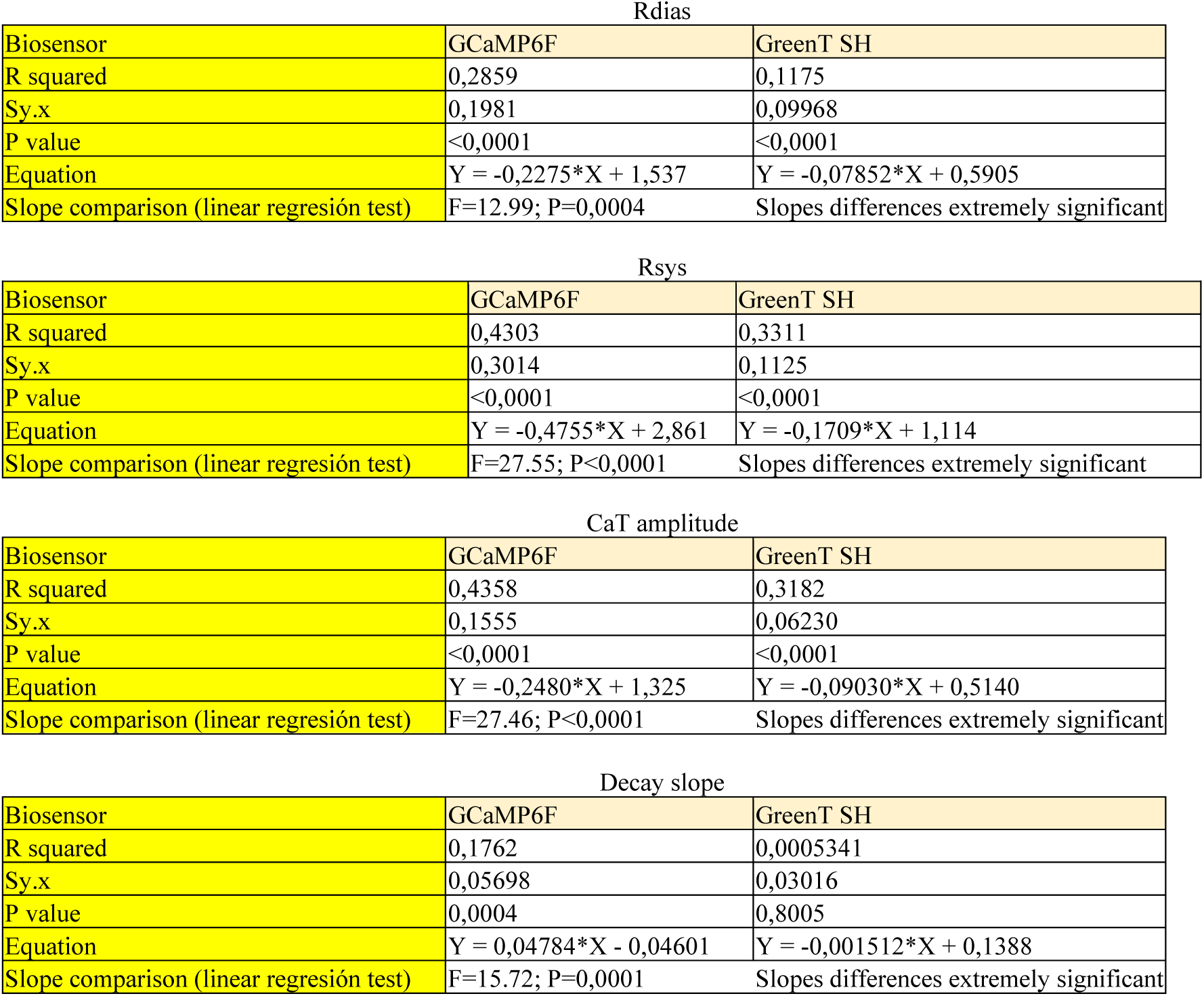
Slopes GCaMP6f versus GreenT-SH.

